# Linking cryoEM imaging to cellular identity by laser microdissection

**DOI:** 10.64898/2026.11.27.769704

**Authors:** Nikolai Petrosian, Ulises E. Rodriguez-Cruz, Charles F. Ericson, Christoph Greb, Valeria Souza, Martin Pilhofer

**Affiliations:** Department of Biology, Institute of Molecular Biology & Biophysics, Eidgenössische Technische Hochschule Zürich, Otto-Stern-Weg 5, Zürich, Switzerland; National Autonomous University of Mexico, Av. Universidad 3000, 04510 Coyoacán, Mexico City, Mexico; Texas State University, San Marcos, Texas, USA; Leica Microsystems CMS GmbH, Wetzlar, Germany

## Abstract

Cryo-electron tomography (cryoET) is a powerful imaging method for studying model organisms from all domains of life. However, the overwhelming majority of archaeal and bacterial species cannot be cultivated or can only be enriched in mixed populations. Applying cryoET to environmental or complex samples presents a challenge regarding the identification of the imaged cells.

Here we present an experimental approach to correlate cryo-electron microscopy (cryoEM) imaging with genomic identification of cells. We combine cryoEM imaging with laser microdissection and capture for subsequent analysis. Single or multiple cells are dissected directly from the EM grid and subjected to DNA amplification via PCR or whole genome amplification. Sequencing of the amplified DNA enables confident species identification. Moreover, it is possible to assemble genomes from the amplified DNA, delivering valuable insight beyond identification. We further explored the effect of electron beam-induced damage on the workflow and found that the approach is compatible with the acquisition of 2D-projection images. Finally, we were able to identify Asgard archaea from an enrichment culture. Our strategy gives access to the identity and genomes of microbes from complex or environmental samples and allows the correlation with high-resolution imaging of similar morphotypes.

The developed methods will be beneficial for studies of environmental and clinical samples, and they may also be adapted for the single-cell investigation of model organisms.

## Introduction

Cryo-electron tomography (cryoET) has emerged as a powerful technique for studying the biology of microbes^1^. Cultures are typically plunge-frozen in a cryogen and imaged in cryogenic conditions, thereby preserving the cells in a frozen-hydrated near-native state. When cryoET is applied in a multiscale imaging approach, it frequently resolves the structural biology of macromolecules *in situ* and it also delivers insights into the cell biology of the organism. CryoET of bacteria and archaea has led to groundbreaking insights addressing problems in metabolism^2^, cell-cell interactions^3^, evolution^4,5^, secretion systems^6^, cytoskeleton^7,8^, motility^9^, chemotaxis^10^, cell envelope organization^11^, cell division^12^, symbiosis^13^, as well as pathogenicity^14^. Most of these studies were performed on pure cultures of model organisms. The vast majority of archaea and bacteria, however, are not cultivatable and/or they thrive in mixed and sometimes complex populations of different species^15,16^.

In order to address biological problems in complex or environmental microbial populations, the field of environmental microbiology relies heavily on traditional culture independent and next-generation physiology techniques^17^ such as meta-genomics, meta-transcriptomics, fluorescence *in situ* hybridization (FISH)^18^, Raman microspectroscopy^19,20^, stable isotope probing (SIP)^21–23^, microautoradiography (MAR)^24^, nano-scale secondary ion mass spectrometry (nanoSIMS)^25,26^, bioorthogonal noncanonical amino acid tagging (BONCAT)^27,28^ and bioinformatics^29^. CryoET is highly complementary to these techniques, since it would offer high-resolution imaging insights into individual cells. The challenge of applying cryoET to samples with increasing complexity, however, is determining the identity of the imaged cell.

In recent years, there were several studies which applied different approaches for the identification of organisms in samples imaged by cryoET. Pioneering research performed FISH using rRNA-targeted clade-specific fluorescent probes on the EM grid after imaging by cryoET^30^. This approach provides precise correlation of cryoET data with the cell’s identity; however, high electron dose reduces the FISH signal, limiting the application of this method. Furthermore, prior knowledge about the target organism or the microbial composition of the sample in general is required for the design of specific probes. Another recent approach for the confirmation of a cell’s identity was the analysis of ribosomes inside of a cell by cryoET imaging followed by subtomogram averaging; however, obtaining high enough resolution for confident identification is challenging and prior knowledge about the organism is required^4^. Recently, also focused ion beam secondary ion mass spectrometry (FIB-SIMS)^31^ and matrix-associated laser desorption/ionization mass spectrometry (MALDI-MS)^32^ approaches were used to analyze cells after cryoET imaging on EM grids. FIB-SIMS enabled the detection of inorganic molecules in imaged cells and provided information about the localization and storage of different chemicals; however, this information does typically not allow for identification^31^. The application of MALDI-MS enabled the distinction of different eukaryotes and even cells in different metabolic states by the analysis of lipid composition^32^. This identification, however, requires reference samples and prior knowledge on the organism of interest. Finally, correlation of cryoET with cryo-light microscopy (cryoLM) is a powerful approach in cell biology for the detection of cells of interest. This, however, requires genetic manipulations and labeling approaches that are not applicable to mixed populations and environmental samples^33^.

Here we develop an approach for the *de novo* identification of individual microbial cells from a vitrified EM grid by applying ‘laser <u>m</u>icro<u>d</u>issection (LMD)’ to isolate subpopulations of cells from an EM grid, followed by identification. LMD microscopes are frequently used to study eukaryotic cells in different fields of biology^34,35^, such as oncology^36–38^, neuroscience^39–41^, developmental biology^42,43^, and plant biology^44,45^. Captured cells or tissues are then typically analyzed by genomics^38,46^, transcriptomics (RNA-seq)^40,42^, proteomics^39,47,48^ including studies of protein PTMs^49,50^, or lipidomics^51–53^, and glycomics^54^. Nevertheless, application of LMD to archaea and bacteria is limited by resolution of light microscopy, which often prevents precise morphotype annotation as well as the precise separation and capture of distinct cells.

## Results

### Integration of cryoEM imaging with identification of microbial cells

For the integration of cryoEM imaging with species identification, we utilize the concept of laser microdissection (LMD), which we hypothesized would allow for the isolation and collection of selected cells from the EM grid after imaging in the cryo-transmission electron microscope (cryoTEM). Captured cells can then be investigated by different DNA analysis approaches for identification.

Our workflow is shown in Fig. 1 and starts by plunge-freezing a sample of microbial cells on an EM grid^55^, followed by collecting 2D TEM images of areas of the grid and recording cryo-electron tomograms of selected cells. The grid is then removed from the cryoTEM, thawed and dried prior to an ethanol fixation step. The grid is then transferred to a LMD instrument— a light microscope that is equipped with a laser for the dissection and collection of selected areas of the sample, allowing the capturing of selected cells. The collected cells are then analyzed using various approaches to either detect specific genes by PCR, or to analyze genomic DNA for the identification of the organism. In the following sections, we elaborate on the individual steps of the workflow in more detail.

**Figure 1.**
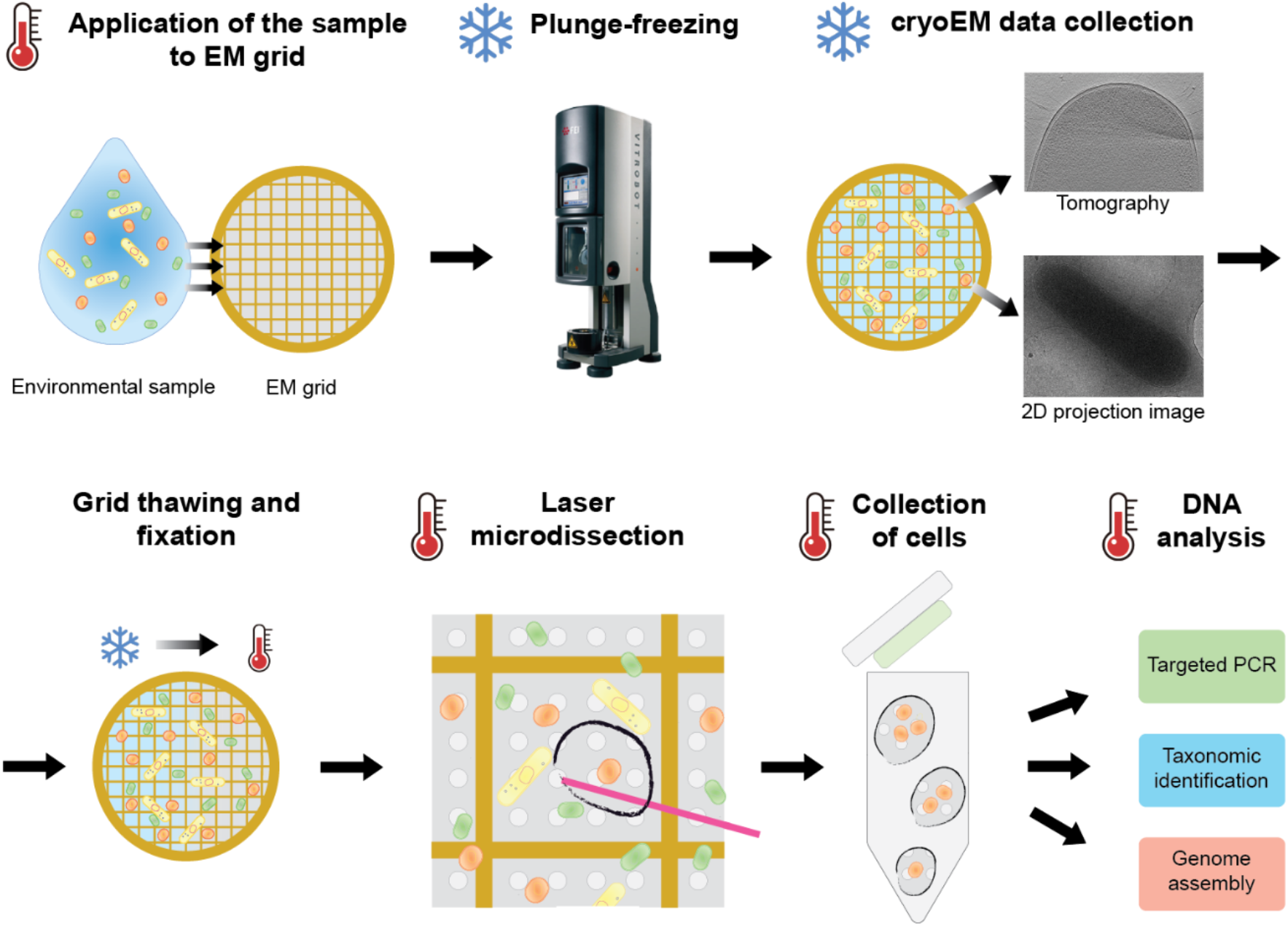
Workflow for the identification of cells on an EM grid using laser microdissection (LMD) A liquid suspension of an environmental sample or bacterial culture is applied onto an EM grid; the excess liquid is blotted away, and the grid is plunged into a cryogen. Cryo-fixed cells are imaged by cryoEM/cryoET and a population of similar-looking cells is imaged using lower-dose cryoEM. Next, the EM grid is thawed and dried prior to an ethanol fixation step. Cells are then captured using a LMD microscope. Finally, the DNA from the collected cells is analyzed using various approaches to identify the target organism and/or assemble its genome.

### Carbon support and cells on the grid are preserved after thawing and fixation

The first challenge that had to be addressed was the transfer of the EM grid from the cryogenic conditions inside the cryoTEM to room temperature, while preserving the carbon support and positions of cells on the support. In order to optimize this step, vitrified grids with bacterial cells were removed from the autoloader, stored in liquid nitrogen and subjected to different procedures: (1) drying the grid in ambient air, and (2) transferring the grid directly into ice-cold 99% ethanol, followed by drying in ambient air. Grids were then analyzed in a light microscope to assess the state of the carbon support. Both procedures resulted in good preservation of carbon squares for grids that were never imaged in the cryoTEM or imaged at lower electron doses (Extended Data Table 1). However, both procedures resulted in significant damage of the carbon support for grids that were imaged at higher electron doses (Extended Data Table 1), rendering these grids unusable for downstream processing (Fig. 2A). The usage of different grid types and carbon thickness did not improve grid square preservation. We therefore devised a more gentle approach, in which the grid was removed from the liquid nitrogen and incubated for ∼3 min in the nitrogen atmosphere above the liquid nitrogen bath, followed by fixation in ice-cold 99% ethanol and drying it in ambient air (Fig. 2B). This procedure resulted in a significant improvement of the preservation of carbon squares, with some grids showing no damage at all (Fig. 2C).

**Figure 2.**
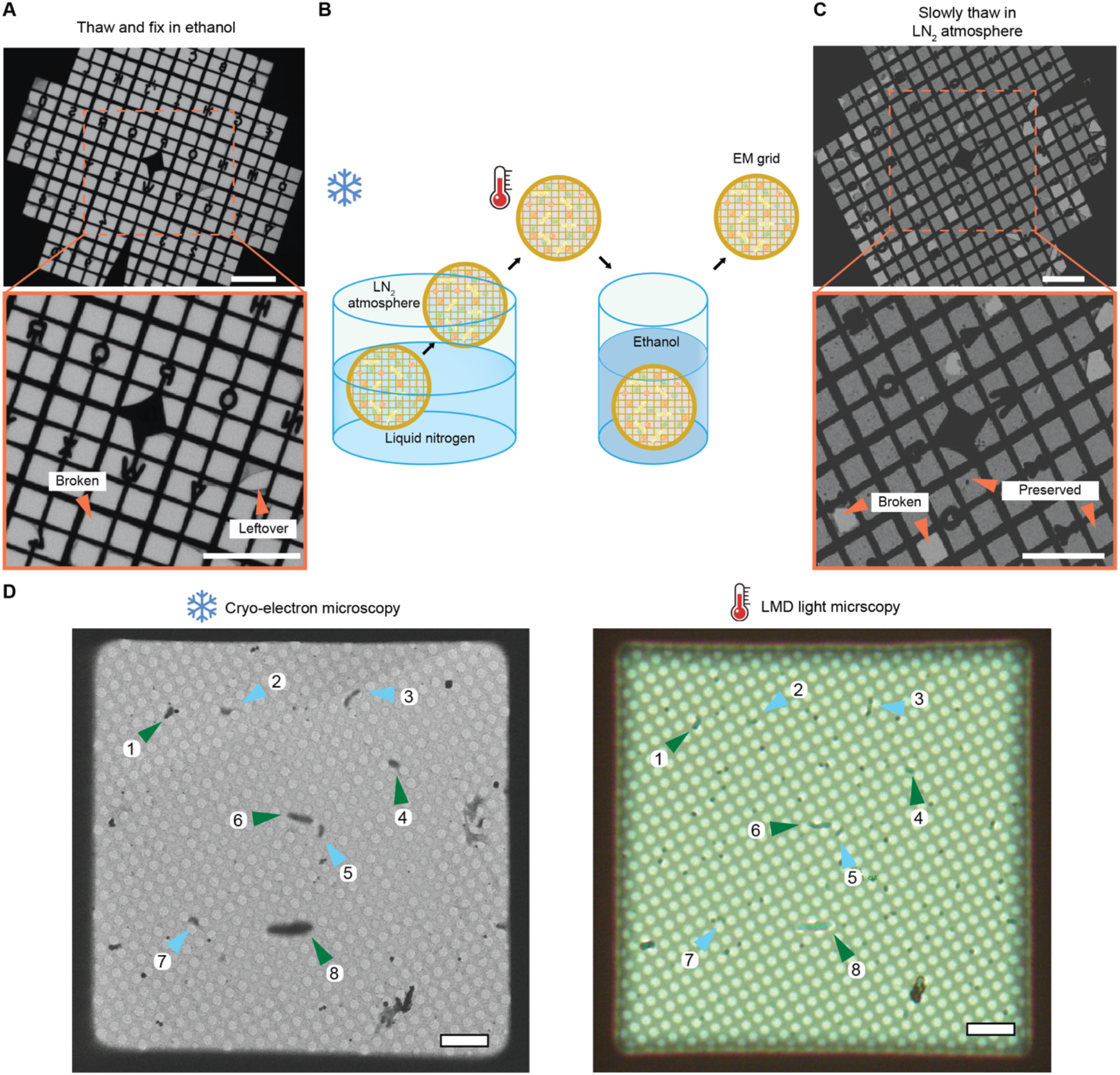
Carbon support and cells on the grid are preserved after thawing and fixation. **a.** Example of a cryoEM-imaged grid that was directly fixed in ethanol, revealing severe breakage of the carbon support on most squares. Shown is an LM image taken after fixation. Examples of broken and partly preserved (“leftover”) grid squares are annotated on zoomed-in image (lower panel). Scale bars, 300 µm. **b.** Shown is a procedure to improve carbon support preservation by thawing of the grid in the nitrogen atmosphere, followed by fixation in 99% ethanol. **c.** Example of a cryoEM-imaged grid that was treated according to the schematic in (b), showing that most squares are well preserved. Shown is an LM image taken after fixation. Examples of broken and preserved grid squares are annotated on zoomed-in image (lower panel). Scale bars, 300 µm. **d.** CryoEM and room temperature LM (recorded on MMI CellCut microscope) images of the same area of EM grid with *E. coli* and *C. crescentus* cells. Arrowheads/numbers were added to number the same *E. coli* (green arrowhead) and *C. crescentus* (cyan arrowhead) cells in both images, showing that positions of cells are well preserved. Scale bars, 10 µm.

Next, we investigated potential cell movement or detachment caused by the transfer to room temperature. We correlated cryoEM images of a mixed culture with room temperature LM images (acquired on the LMD instrument) of the same grid after the fixation procedure (Fig. 2D, Extended Data Fig. 1A,B). We observed a generally high level of preservation of bacterial cells and their positions with respect to each other, with occasional events of detachments or relocations.

### Efficient laser microdissection and capture from EM grids

We used two different types of LMD instruments, Leica LMD7 (Leica Microsystems)^56^ and Molecular Machines & Industries MMI CellCut (MMI AG)^57^, that use different strategies to collect the dissectates. In both of these instruments, cells or tissues are applied to a slide consisting of a polyethylene terephthalate (PET) or polyethylene naphthalate (PEN) membrane that is held in a metal frame. While the Leica LMD7 captures dissected areas by gravity underneath the membrane, collection in the MMI CellCut system is facilitated by a collection tube with an adhesive cap that picks up the dissected area from top of the membrane (Extended Data Fig. 2A,B). Since our approach requires the dissection from a cryoEM grid, both setups had to be adapted. The typical cryoEM grid assembly consists of a carbon-coated metal mesh (the grid) that is clipped into a special O-ring (‘Autogrid’) that facilitates stability and loading into the cryoTEM (Fig. 3A). We developed different setups that are compatible with either bare grids or grids clipped into an Autogrid holder.

**Figure 3.**
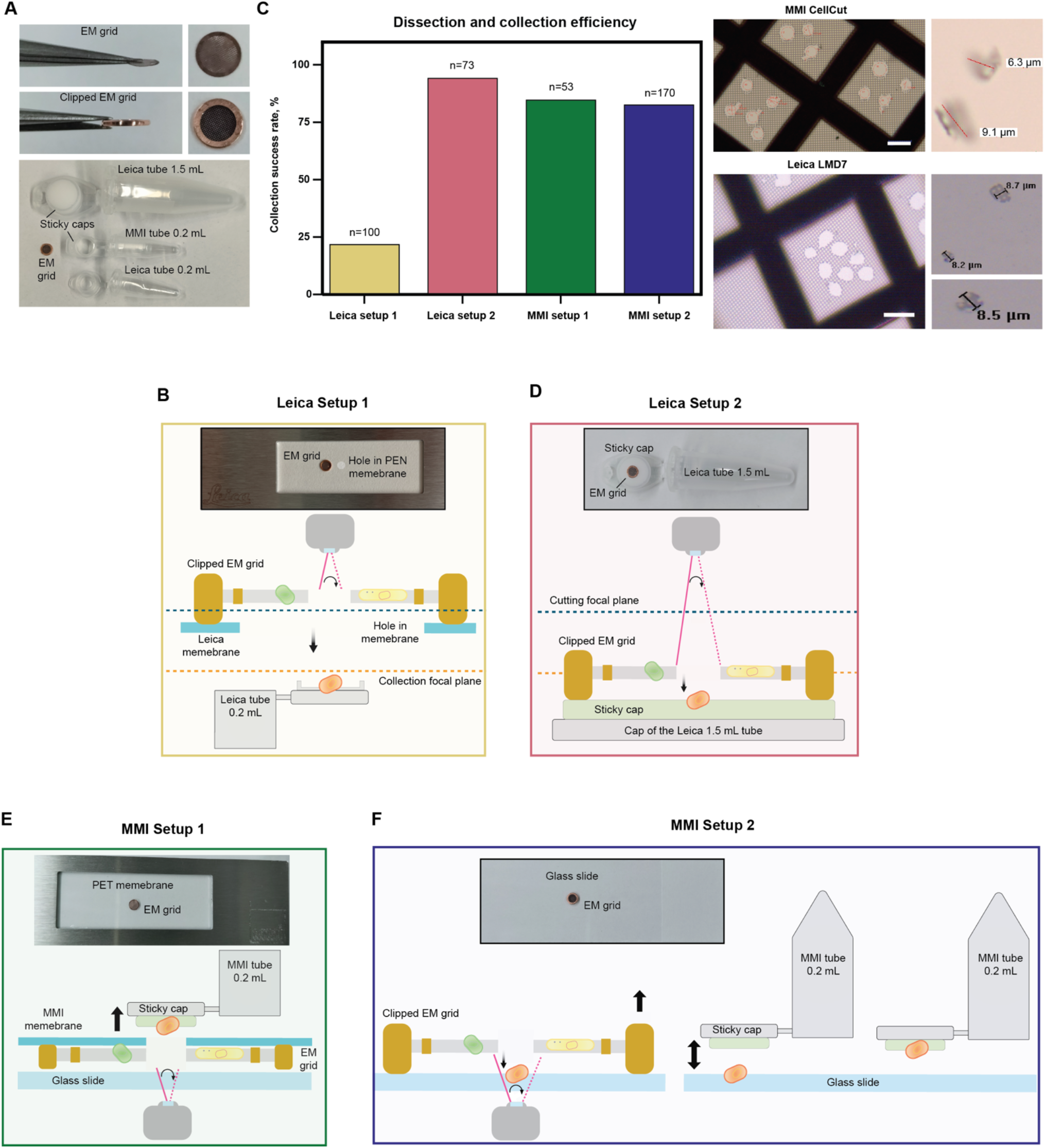
Efficient laser-microdissection and capture from EM grids. **a.** Images of bare (unclipped) and clipped grids, as well as images of various LMD collection tubes. Note that caps of the tubes are adhesive. **b.** Leica setup 1: collection by gravity, clipped EM grid placed on PEN membrane, dissected cells collected into cap of the tube underneath the membrane. **c.** Chart (left panel) showing collection success rates of the four collection strategies. Images of dissected grids with the excised collected areas of the grids are shown in right panels. Scale bars, 30 µm. **d.** Leica setup 2: collection by gravity, clipped EM grid placed directly onto the adhesive cap of the tube, dissected cells collected directly into cap of the tube. **e.** MMI setup 1: collection with sticky cap, unclipped grid placed between PET membrane and glass slide, cells collected from top by adhesive cap of the tube. **f.** MMI setup 2: collection by gravity and with sticky cap, clipped grid placed directly onto glass slide without membrane. After dissection, grid is removed and cells are collected from top by adhesive cap of the tube.

To create a setup for the Leica LMD7, we placed the EM grid directly onto the PEN membrane and removed the PEN membrane underneath the grid using the laser, so that subsequently dissected targets could fall into a tube located underneath the membrane (Leica setup 1, Fig. 3B). The observed collection efficiency with this setup was only 22 % (n=100) (Fig. 3C). Due to electrostatics, the dissected samples frequently did not fall into the tube, but were rather attracted to other parts of the EM grid or the PEN membrane (Extended Data Fig. 2C). To overcome this issue, we tested several approaches to improve efficiency by changing the charge of grids/tubes/slides; testing different slide designs; grounding the grid and slide; incubating grids and glass slides in water or ethanol before dissection; and carbon coating the tubes. These adaptations did not significantly improve collection efficiencies. We therefore developed another setup (Leica setup 2), for which we placed the clipped EM grid directly onto the adhesive cap of a 1.5 mL collection tube located underneath the PEN membrane, allowing the dissected targets to fall directly onto the adhesive cap for collection (Fig. 3D). Using this setup, 94.5% (n=73) of the targets were successfully collected onto the cap (Fig. 3C).

For the initial MMI CellCut setup (MMI setup 1), bare (unclipped) EM grids were placed between a glass slide and the PET membrane (Fig. 3E). We dissected the target area on the EM grid and collected it from the top with a microcentrifuge tube which has an adhesive cap (Fig. 3A). 85% (n=53) of the dissected targets could be captured with this setup (Fig. 3C). Clipped EM grids, however, are incompatible with this setup due to the thick O-ring between the glass slide and the PET membrane, preventing attachment of the adhesive cap to the dissected samples. Therefore, we developed MMI setup 2 (Fig. 3F), where we did not use the MMI slide at all. We placed the clipped EM grid directly onto a glass slide and dissected the target area on the EM grid. Because of the distance between the glass slide and the EM grid, the dissected targets fall down by gravity. After successful dissection, we removed the EM grid and picked the dissected targets from the glass slide using the adhesive cap (Fig. 3F). Using this “MMI setup 2,” we were able to collect 82.9% (n=170) of the dissected targets. We thus developed efficient target collection setups for both instruments that are compatible with clipped EM grids.

### PCR allows for detection of single cells

Having optimized the LMD step to collect cells from the grid, we then explored the possibility to identify these cells by amplification of DNA using PCR primers that specifically targeted genes encoded on a plasmid or on the chromosome. First, we used an *E. coli* strain containing a pBAD-mCherry high-copy number plasmid, thus having many copies of the mCherry gene per cell. LMD was performed on a MMI CellCut microscope (setups 1 and 2), using grids that were plunge-frozen and thawed/fixed as described above but not imaged in the cryoTEM. We dissected different numbers of cells from the grid, performed PCR amplification of a 698 bp fragment of the mCherry gene and detected amplification by gel electrophoresis (Fig. 4A). We observed a 100% success rate for detection with multiple cells and an 82% success rate for single cells (n=22, n is number of dissection replicates, tubes with captured areas). The remaining unsuccessful attempts are likely due to laser damage of cells, loss of cells during LMD, inefficiency in cell lysis, or amplification failure. Importantly, the control of captured carbon support areas without any cells resulted in the absence of any amplification.

**Figure 4.**
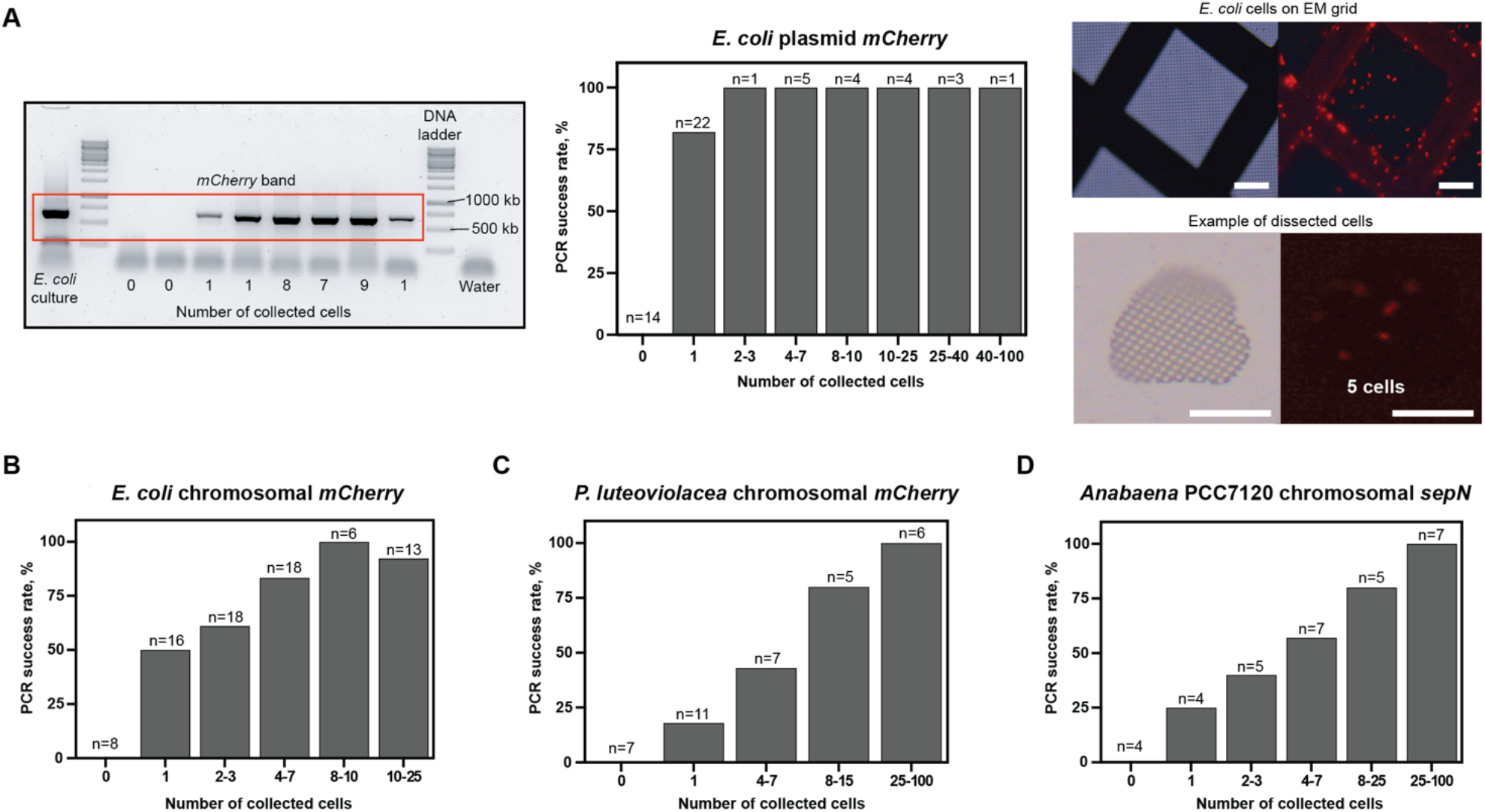
PCR allows single-cell species detection. **a.** Shown is the PCR detection of *E. coli* cells encoding *mCherry* on a plasmid after collection by LMD (MMI setups). The agarose gel (left) shows amplification results for different numbers of captured cells. Bar chart (middle) showing high PCR success rates for captured cells, while no amplification was seen for an empty area dissected from the grid (0 cells). Right panels showing representative LM images of *E. coli* cells on carbon support. Representative images of cells before or after dissection are shown. Scale bars, 30 µm. **b.** Chart showing *mCherry*-PCR success rate for the *E. coli* strain with *mCherry* encoded on the chromosome. >50% amplification success rates were observed for different numbers of captured cells, while no amplification was seen for 0 cells. **c.** Chart showing *mCherry*-PCR success rate for the *P. luteoviolacea* strain with *mCherry* encoded on the chromosome. Amplification success rates increased with an increasing number of captured cells, while no amplification was seen for 0 cells. **d.** Chart showing *sepN* -PCR success rate for the *Anabaena* PCC7120 strain with *sepN* encoded on the chromosome. Amplification success rates increased with an increasing number of captured cells, while no amplification was seen for 0 cells.

Next, we approached the detection of an mCherry fragment encoded on the chromosome of an engineered *E. coli* strain. We observed a 50% (n=16) PCR success rate for single cells (Fig. 4B). Furthermore, the PCR success rate improved, as the number of captured cells increased, approaching 100% for 8 pooled cells (n=6). Importantly, excluding the ethanol fixation step during thawing resulted in a significant drop in PCR efficiency (Extended Data Fig. 3A), while the additional step of air drying the grid before fixation had no significant effect on PCR success rate (Extended Data Fig. 3B).

To further validate our workflow, we tested it on different organisms and the detection of different DNA fragments. First, we cloned mCherry into the chromosome of the marine bacterium *Pseudoalteromonas luteoviolacea*, a marine bacterium that grows at conditions different from those used for *E. coli*. After capturing different numbers of cells, we performed PCR and observed an 18% PCR efficiency for single cells (n=11), and a 100% for more than 25 cells (n=6) (Fig. 4C). Our results were also validated by sequencing the amplified mCherry fragments (sequenced fragments had 95-99% identity with *mCherry*). As another test case, we used a wildtype strain of *Anabaena* PCC7120, a filamentous cyanobacterium, and we targeted the gene *sepN*^58^. We observed a 25% PCR success rate for single cells (n=4), and 100% if more than 25 cells were collected (n=7) (Fig. 4D). Finally, as further controls, we confirmed the absence of any amplification of *sepN* from collected *E. coli* cells and *mCherry* from *Anabaena* PCC7120 and *Caulobacter crescentus* cells (Extended Data Fig. 3C-E).

In summary, these experiments show that our approach can identify individual cells from an EM grid by LMD and PCR amplification of specific DNA fragments.

### *De novo* identification and genome assembly

While targeting unique genes by PCR can be a powerful approach for species identification, the approach requires prior knowledge about the sample, which is often missing. Therefore, we tested *de novo* identification of cells using two different approaches: i) 16S rRNA amplicon sequencing and ii) genome sequencing, which are outlined below. For 16S rRNA profiling, we dissected and collected batches of 0, 2, 5, 11/15, and 45 *E. coli* cells, respectively, with three replicates for each condition. Next, we amplified the V4 region of the 16S rRNA gene (Earth Microbiome Project primer set 515 F and 806R)^59,60^, performed short-read Illumina sequencing, processed the data with *Decontam*, a bioinformatic tool for contaminant species detection^61^, and we plotted the output relative and absolute read abundances (Fig. 5A,B and Extended Data Fig. 4). For relative abundances (Fig. 5A), we found that in 10 out of 12 samples *E. coli* was the most abundant organism (71.6 -100%). *E. coli* was absent from 2 out of 3 negative controls (area without cells captured from the grid), in the remaining negative control *E. coli*, relative abundance was 5.1% (142 absolute abundance). For absolute abundances (Fig. 5B), samples with a higher number of collected cells yielded a higher number of *E. coli* reads. This higher read count increases the confidence that the detected sequences represent a true biological signal rather than background contamination. Therefore, the approach of 16S rRNA profiling is compatible with the *de novo* identification of organisms, while the confidence of identification increases with an increased number of dissected cells from the grid.

**Figure 5.**
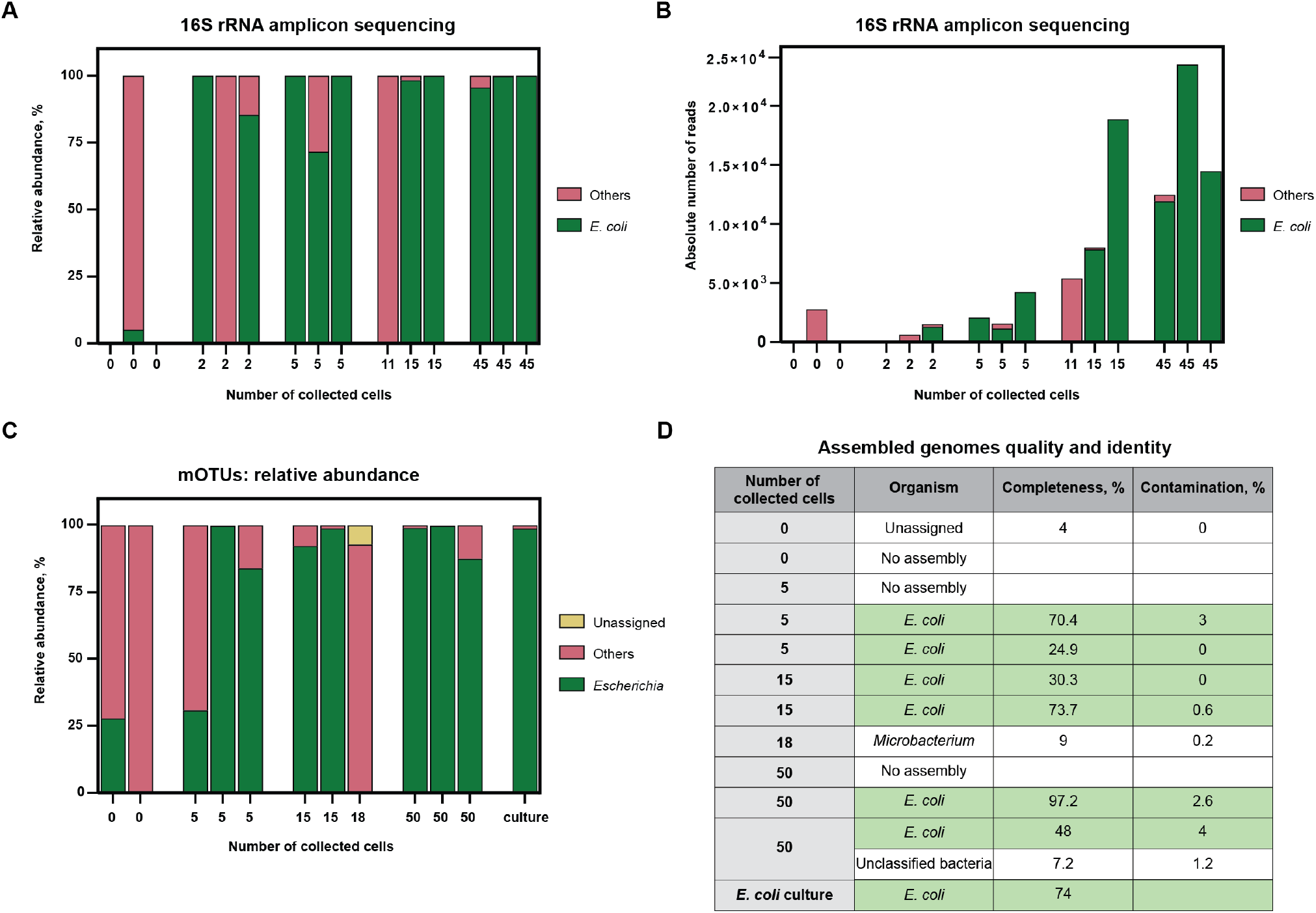
*De novo* identification and genome assembly. **a.** Chart showing the identification by 16S rRNA amplicon sequencing after LMD and capturing different numbers of *E. coli* cells. Shown are relative abundances after analysis with *Decontam*. For 10 out of 12 samples, *E. coli* was the prevalent organism, while almost no *E. coli* was present in the 0 cell samples (empty area of dissected carbon). **b.** Chart shows absolute read numbers for the dataset shown in panel **(a)**. An increasing number of captured cells resulted in a higher number of absolute reads. **c.** Chart showing the identification by WGA and shotgun sequencing after LMD and capturing different numbers of *E. coli* cells. Shown are relative abundances that were calculated using *mOTUs* (unassigned clusters of marker genes were re-analyzed as described in Methods). For 7 out of 9 samples, *E. coli* was the prevalent organism, while 0% and 25% of *E. coli* was detected in the 0 cell samples. The “culture” sample was used as a high-biomass comparison. **d.** Table shows the assembled genomes’ identity and quality (completeness and contamination) for the same samples as panel (**c)** after WGA and shotgun sequencing. For 6 out of 9 samples *E. coli* genomes could be assembled. For the remaining 3 samples as well as for the 0 cell samples, no *E. coli* genomes were obtained.

As an alternative to 16S rRNA profiling, we also explored the use of genome sequencing for species identification. We again captured various numbers of *E. coli* cells (5, 15/18, 50) in triplicates and subjected them to whole-genome amplification (WGA)^62^ via multiple displacement amplification (MDA)^62^. The amplified DNA was then subjected to short-read Illumina sequencing. Finally, we utilized the shotgun sequencing dataset to calculate relative abundances using *mOTUs*^63–65^, a bioinformatic tool that analyzes relative abundance using clusters of normalized marker genes. Consistent with the previous 16S rRNA profiling result (Fig. 5A), *E. coli* was by far the most abundant organism in 7 out of 9 samples with dissected cells (Fig. 5C and Extended Data Fig. 5).

Beyond taxonomic identification, assembling the genomes of microorganisms directly from the EM grid could offer insights into the organism’s biology without requiring prior cultivation. To determine if our workflow could yield complete genomes from a limited number of cells, we used the same shotgun sequencing dataset to assemble genomes. For each sample, we obtained initial assemblies, performed binning and concatenated assemblies with similar taxonomy, and we then analyzed the quality of the genomes (completeness and contamination) and their taxonomic identity (Fig. 5D). For seven out of nine samples, we obtained at least one genome assembly. Out of these seven samples, we obtained five times *E. coli* as the only genome assembly outcome, while in one case we obtained two genomes (*E. coli* and an unclassified organism). Besides being able to deliver the identity of the cells in most cases, it was interesting to see that a medium-quality genome (70.4% completeness) can be obtained from as little as five dissected cells. By back-mapping the raw reads to the *de novo* assembled genomes, we confirmed that the majority of the total reads indeed originated from *E. coli* (Extended Data Fig. 6A). We observed similar results also for back-mapping the reads to the reference *E. coli* genome (Extended Data Fig. 6B).

Overall, by applying both 16S rRNA profiling and genome sequencing, were able to perform *de novo* identification of organisms from EM grids and also generate genome assemblies for further analysis from low numbers of cells.

### The LMD on grid workflow is compatible with cryoEM imaging

After optimizing different approaches for species identification from EM grids, we investigated the impact of electron beam-induced damage from EM imaging on downstream DNA amplification. Several sets of imaging settings are typically used in a standard cryoET workflow. First, an overview grid atlas is collected at a low magnification, such as 135x, using an electron dose of 0.0001 e⁻/Å². Next, to find target bacterial or archaeal cells, maps of individual squares are often recorded at 2,250x with an electron dose of 0.01 e⁻/Å². Finally, tilt series of individual cells are recorded at 19,500–33,000x with an electron dose of 1–5 e⁻/Å² per tilt image, typically resulting in a total dose of >100 e⁻/Å² for the entire tomogram. Representative images are shown in Fig. 6A.

**Figure 6.**
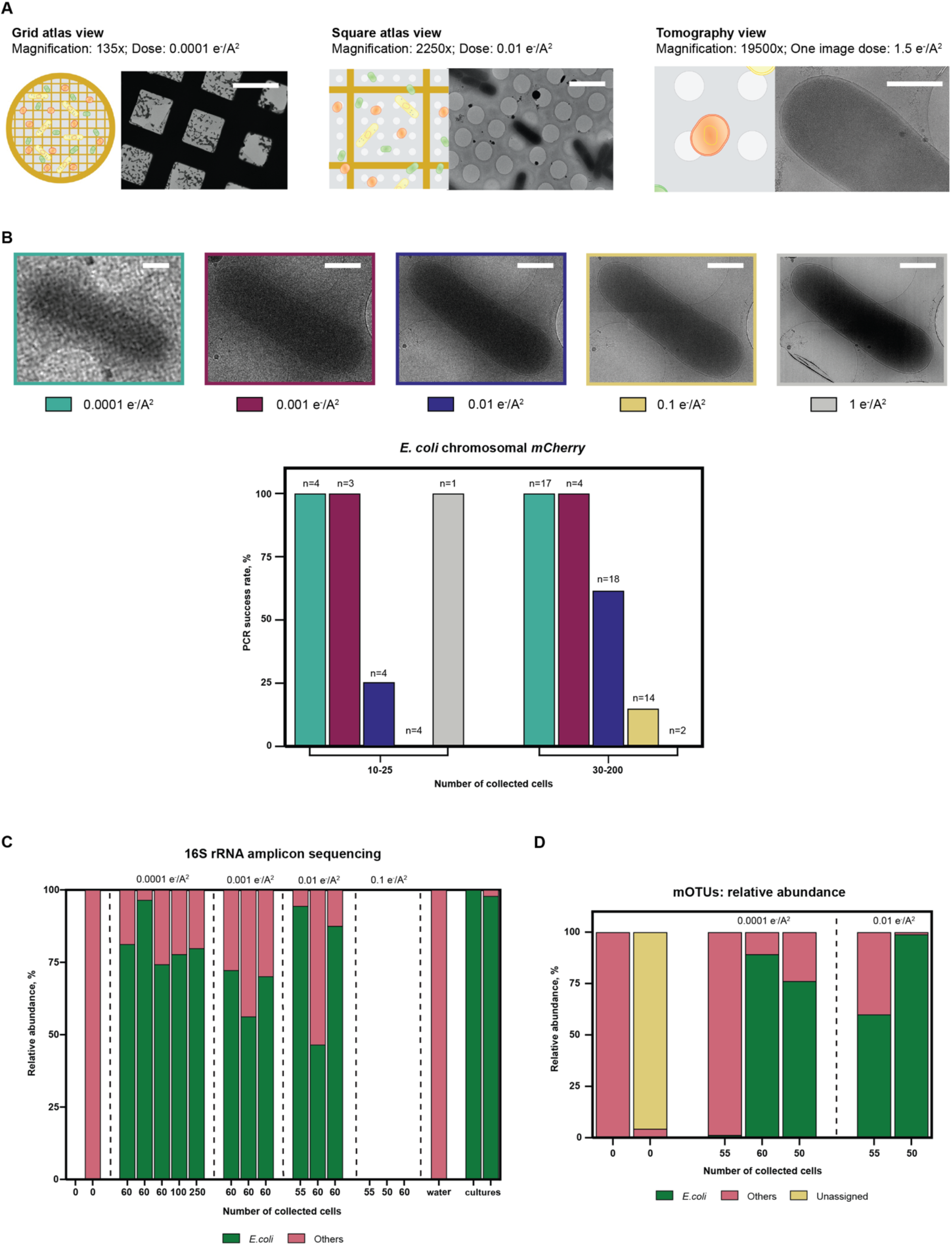
The LMD on grid workflow is compatible with cryoEM imaging. **a.** CryoEM projection images of a grid with *E. coli* cells imaged at magnifications and electron doses that are used in a typical cryoET workflow. Scale bars, 100 µm (left panel), 5 µm (middle panel), 1 µm (right panel). **b.** CryoEM projection images (upper panels) of *E. coli* cells imaged with different electron doses. Chart (lower panel) showing *mCherry*-specific PCR efficiency for different numbers of captured *E. coli* cells that were imaged using different electron doses prior to LMD. 100% amplification rate was observed for 0.0001 and 0.001 e⁻/Å², while for higher doses the efficiencies dropped. Scale bars, 1 µm. **c.** Chart showing the identification by 16S rRNA amplicon sequencing after LMD and capturing different numbers of *E. coli* cells exposed to different electron doses during cryoEM imaging. *E. coli* was the prevalent organism for all samples except for samples imaged at 0.1 e^-^/A^2^. **d.** Chart showing relative abundance for captured *E. coli* cells imaged at 0.0001 and 0.01 e^-^ /A^2^. Relative abundance calculated by *mOTUs* software with re-analyzed manually unassigned gene clusters. *E. coli* shown in green, others in pink, unassigned in yellow.

We systematically analyzed the impact of the electron dose on the efficiency of DNA amplification. *E. coli* cells with genomic *mCherry* were plunge-frozen and loaded into a cryoTEM, and a grid atlas overview was recorded at 0.0001 e⁻/Å². Different grids were then additionally exposed to/imaged with electron doses ranging from 0.001 to 1 e⁻/Å², followed by LMD and *mCherry*-specific PCR amplification. We observed a 100% PCR success rate for cells that were exposed to either 0.0001 or 0.001 e⁻/Å², whereas PCR efficiencies dropped for doses of 0.01 e⁻/Å² (25 and 61.1%) and 0.1 e⁻/Å² (0 and 14.3%) (Fig. 6B). These data suggest that increasing electron doses cause DNA damage that results in lower PCR efficiency.

Next, in order to explore an identification method that does not require prior knowledge of the sample, we performed LMD, followed by 16S rRNA profiling on grids that were imaged and exposed with doses from 0.0001 to 0.1 e⁻/Å². We observed *E. coli* prevalence (46.5-96.3%) in all samples excluding samples imaged at 0.1 e⁻/Å² (Fig. 6C). Notably, the total number of reads for cells imaged at 0.01 e⁻/Å² was slightly lower compared to 0.0001 and 0.001 e⁻/Å², and also more variable between replicates (Extended Data Fig. 7).

Furthermore, we tested the WGA and shotgun sequencing approach also on grids that were exposed with either 0.0001 or 0.01 e⁻/Å². We calculated the relative abundance for each sample using *mOTUs* and found that *E. coli* was the prevalent organism (60-98.9% relative abundance) in four out of five samples (Fig. 6D and Extended Data Fig. 8).

Together, these data suggest that detection is possible after exposure to low electron doses of 0.0001-0.01 e⁻/Å² by utilizing different DNA amplification and analysis approaches. Having determined this envelope experimentally, a variety of imaging settings can be tuned to optimize image quality, while keeping the electron dose constant. A few examples for such optimized images are shown in Extended Data Fig. 9.

### Validation of the workflow with mixed cultures

Having established the range of electron dose that is compatible with downstream identification, we validated our workflow using two different types of mixed cultures, namely a synthetic mix of *E. coli* and *Caulobacter crescentus* cells, as well as an Asgard archaeal enrichment culture^4^.

We froze grids with a mixture of *E. coli* (carrying *mCherry* on a plasmid) and *C. crescentus* cells, which can be distinguished by their morphology, i.e. *C. crescentus* cells are stalked and have a low cell width in contrast to *E. coli*. These morphotypes, however, could not be confidently distinguished by imaging the grid in the MMI CellCut LMD instrument (Fig. 7A, left). We therefore imaged grid squares by cryoTEM at two different settings, exposing the cells to different amounts of electron dose (condition 1: 135x, 0.00015 e⁻/Å² vs. condition 2: 1550x, 0.0015 e⁻/Å²). Both settings allowed for a significantly improved assessment of the morphotype compared to LMD. While this assessment was unambiguous for the dose of condition 2, the condition 1 settings did not always allow for a clear distinction between the morphotypes due to the lower image quality (Fig. 7A). Nevertheless, we used both imaging settings to guide the dissection and capturing of cells, followed by *mCherry*-specific PCR for the detection of *E. coli* cells (Extended Data Fig. 10). For condition 2 (higher dose), 87.5% of the attempts to detect an *E. coli* morphotype as *E. coli* were successful, whereas none of the *C. crescentus* morphotypes showed a signal (Fig. 7B). For condition 1 the results were less clear, likely owing to mis-assigned morphotypes because the EM images had lower quality.

**Figure 7.**
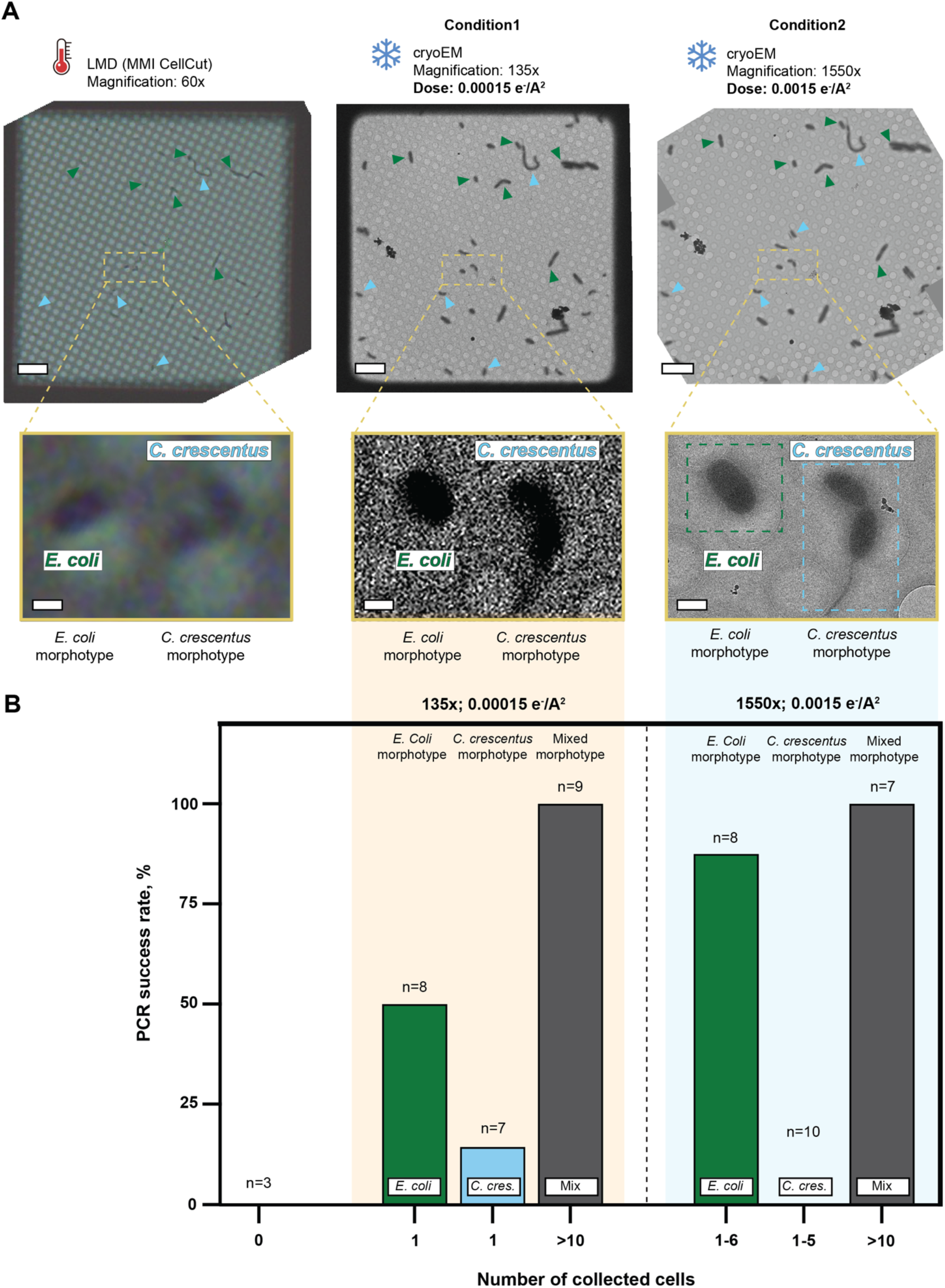
cryoEM imaging allows single-cell identification in mixture of organisms. **a.** Images of the same square on the EM grid, visualized with: highest magnification on MMI CellCut (left panel); lower magnification cryoEM imaging (middle panel); higher magnification cryoEM imaging (left panel). Arrowheads indicate examples of *E. coli* (green) and *C. crescentus* (cyan) cells. Scale bars, 10 µm (upper panels) and 1 µm (lower panels). **b.** Bar chart showing mCherry-specific PCR efficiency for *E. coli* cells (green), *C. crescentus* cells (cyan) and a mix of both (grey) imaged at different magnifications and electron doses.

Next, we analyzed a more complex sample, namely an enrichment culture of the Asgard archaeal organism ‘*Candidatus* Lokiarchaeum ossiferum’^4^. While Asgard archaea are important for addressing questions in evolutionary cell biology, the identification of Asgard cells presented a challenge in previous studies because the enrichments typically also contain multiple co-cultured bacterial and archaeal species^4,5^. Asgard cells have a unique cell plan with cell bodies (typically 0.3–1.0 µm in diameter) that are connected by thin protrusions.

The size and density of Asgard cells prevents them from being detected by LM in the LMD instrument (data not shown), therefore necessitating an EM-guided LMD approach. We first explored cryoEM imaging settings that allowed for visualization of the cells on the EM grid and that were at the same time compatible with downstream identification by PCR (Extended Data Fig. 11). We then used suitable imaging conditions to screen EM grids of a frozen enrichment culture (Fig. 8A), transferred the screened grids to the MMI CellCut instrument and used the EM information to dissect and capture different numbers of cells with a “Loki” morphotype. Samples were amplified by PCR using Lokiarchaea-specific primers (LkF and LkR)^4^ and the amplified products were analysed by gel electrophoresis (Fig. 8B). We observed 16.7% (n=12) PCR efficiency for cases when 1-5 cells with a “Loki” morphotype were dissected and captured, while the efficiency was at 50% when more than 6 cells were pooled and analyzed (note n=6 due to the challenge of finding enough cells on the grid). As controls, we captured an empty area from the grid square (n=13) and cells with a “non-Loki morphotype” (n=8) and observed 7.7% and 0% PCR efficiency, respectively. Finally, we also dissected areas with a mixture of “Loki” and “non-Loki” morphotypes and observed 75-83.3% (total n=14) PCR efficiency.

**Figure 8.**
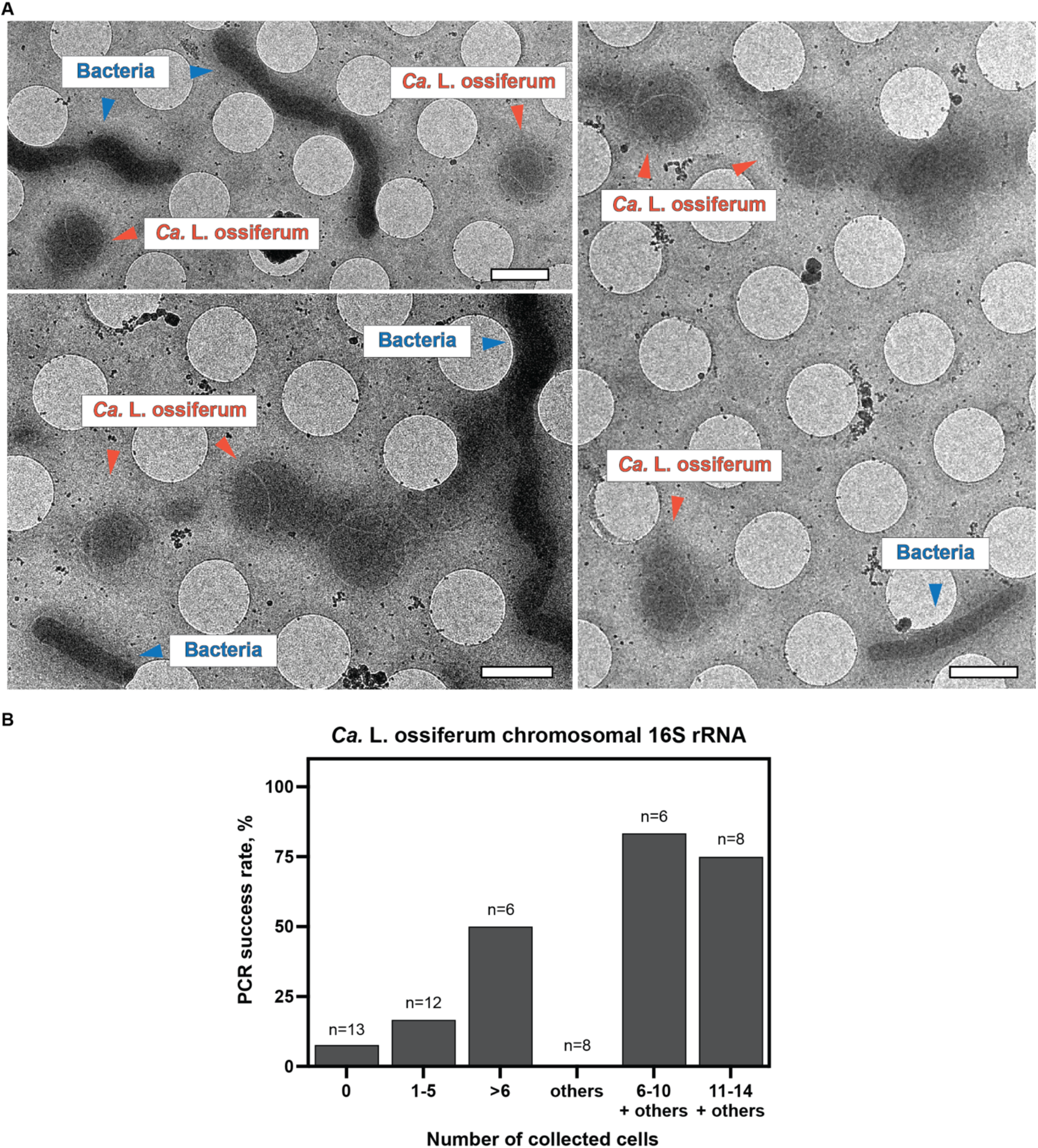
Detection of Asgard archaea in a non-axenic enrichment culture. **a.** Example images of grid areas with ‘*Ca.* L. ossiferum’ cells from an enrichment culture. Arrowheads identify examples of ‘*Ca.* L. ossiferum’ morphotypes (red) and bacterial morphotypes (blue). 2D projection images were collected at 1200x magnification with an electron dose 0.0005 e⁻/Å². A Fourier low pass filter of 0.1-0.15 was applied to the collected images in IMOD software. The 2D projection images were used to guide the dissection of Asgard cells in the LMD microscope. Scale bars, 2 µm. **b.** Bar chart showing Asgard-specific PCR efficiency for empty captured areas (0 cells), collected cells with Loki morphotype (1-5 and >6), collected cells with a non-Loki morphotype (others) and collected cells with mixed morphotypes. Numbers represent captured cells number with characteristic Loki morphotype. Note that the low *n* is due to the challenge of finding cells on the grid for this challenging sample.

Altogether, our experiments show that the EM-guided LMD approach can be applied to challenging mixtures of organisms. Depending on the complexity and morphotypes of the sample, it is possible to choose the number of pooled cells, the number of replicates and the controls to allow for confident identity assignment of a morphotype to a microbial species.

## Discussion

In order to identify or specifically detect cells on an EM grid, several approaches have been explored; however, their main common limitation is the requirement of prior knowledge about the target organisms and the resulting inability to identify cells *de novo*^4,30–32^. In addition to that, FISH after cryoET imaging is challenged by beam damage; the determination of ribosome structures by subtomogram averaging is extremely low-throughput and only works in exceptional cases where specific structural features like supersized expansion segments are present; and for MALDI-MS the spatial resolution prevents application to bacterial and archaeal cells.

Here, we developed a workflow to detect and identify microbial cells from an EM grid by a combination of cryoEM with LMD and DNA analysis. We benchmark different approaches for identification and evaluate the impact of electron dose on downstream analyses. We showed that our method can be applied to mixtures of cells. In the following sections, we will discuss the advantages and limitations of our methods, as well as the impact on the application of cryoET on environmental and complex samples.

### LMD from EM grid

In order to subject an EM grid to LMD after cryoEM imaging, it has to be transferred to room temperature while preserving the carbon support and the cells’ locations on the carbon support. We developed a procedure to gently transfer the grid to room temperature and fix it in ethanol, which resulted in generally good preservation of both carbon support and the locations of the cells. This approach confirms that cells after cryoEM imaging can still be located at room temperature in the LMD. We observed rare events of cell loss and relocation upon thawing and fixation; however, these may be minimized further in the future by an additional transfer of the frozen grid to a dual beam instrument, which would allow for increasing the temperature over an extended period of time (24 h) inside the column of an electron microscope (as suggested in ref. ^32^). Importantly, the absence of PCR amplification in “zero cell controls” (empty carbon area collected from the grid) in samples of Anabaena PCC7120, *P. luteoviolacaea*, and *E. coli* also indicates that widespread cell lysis upon thawing and fixation does not occur (Fig. 4). However, amplification was detected in a small number of “0 cell control” in *‘Ca. L. ossiferum’* samples, possibly due to a higher concentration of free DNA and lysed cells on the EM grid (Fig. 8B). This factor must be taken into account when analyzing complex environmental samples, which may contain higher levels of free DNA and lysed cells. Accordingly, additional positive and negative controls should be utilized, and employing *de novo* identification approaches might be beneficial for achieving more reliable species detection (see sections below).

Since LMD is typically performed with samples that are applied to a PET membrane support, we developed setups that are compatible with the challenging architecture of an EM grid—in particular the bulky autogrid. Furthermore, electrostatics is another common problem for gravity-assisted collection of even eukaryotic tissue samples that had to be addressed. We successfully implemented efficient collection strategies from clipped and unclipped EM grids for two common LMD instruments (MMI CellCut and Leica LMD7), which may even prove beneficial for standard LMD samples in the future.

### Detection of organisms by specific DNA amplification

Our first approach was the detection of individual or multiple cells by PCR amplification of specific DNA fragments in the target organism. We tested this method for different organisms (Anabaena PCC7120, *P. luteoviolacaea*, *E. coli,* ‘*Ca.* L. ossiferum’) and genes (*mCherry*, *sepN,* Asgard archaeal 16S rRNA). While we observed for all conditions that specific detection was in principle possible from individual cells, the detection efficiencies were higher either with an increasing number of cells that were captured, or with a target encoded on a multicopy plasmid (as compared to a locus on the chromosome). Therefore, targeting genetic loci that are encoded on extrachromosomal elements is likely beneficial for future studies. Our targeted PCR approach can be applied for the detection of species in non-pure cultures or environmental samples where prior knowledge about the presence of a specific gene in a target organism is available. If the prior knowledge is missing, specific primers can be designed based on metagenomics data obtained from the environmental samples or even from the EM grid. Capturing target cells and performing specific PCR can serve as a proof of identity of the same or similar cells imaged by cryoET.

The successful identification/detection of *Ca.* L. ossiferum cells enables the application of our method to other Asgard archaea-containing samples. To date, all isolated Asgard archaeal species are present in co-cultures with other organisms^4,5,66–68^, and many Asgard species lack unique ribosome extensions, resulting in a challenge for the correlation of identity with cryoET data.

### *De novo* identification without prior knowledge

Unlike other approaches, our method enables *de novo* identification without prior knowledge about the samples’ composition. We implemented three alternative strategies: 1) 16S rRNA PCR on the captured cells followed by amplicon sequencing and the analysis of relative abundances, 2) whole genome amplification on the captured cells followed by shotgun sequencing and analysis of marker gene clusters (using *mOTUs*) to determine relative abundances, and 3) using the sequencing dataset from approach 2 for genome assembly and identification. With all three strategies, we achieved confident species identification from as little as five cells, which improved with an increasing number of captured cells.

Regarding 16S rRNA amplicon sequencing, we noticed a higher level of noise/contamination, requiring the analysis of negative controls (captured carbon without cells) and capturing different numbers of cells, which eventually allows for the exclusion of contaminating reads by using the software *Decontam*^61^. When the different strategies are compared with each other regarding the obtainable resolution of phylogenetic classification, working with WGA data (approaches 2/3) is advantageous. Furthermore, WGA datasets are of course much more informative and amenable to further downstream bioinformatic analyses. Beyond species identification, for the first time, we assembled genomes from as little as five cells captured from an EM grid. Assembling genomes from a few cells may be a powerful tool that sits at the sweet spot between metagenomic assembled genomes (MAGs) and single-cell assembled genomes (SAGs), potentially resulting in genome assemblies that are less chimeric than MAGs and more complete and less contamination affected than SAGs.

The *de novo* identification approaches reported here can be applied to various environmental samples and projects, especially because in many cases finding 15 or even 50 target cells on the EM grid is feasible and would enable confident identification. The level of challenge, efficiency and confidence of identification always will be sample dependent, and in complex samples different strategies for confident identification can be applied. Pooling higher numbers of target cells together (preferably many replicates) and also capturing non-target cells and empty areas as negative controls and/or capturing gradually increasing number of target cells (preferably many replicates) and applying *Decontam* will likely allow more confident species identification and correction for false positives and free DNA amplification.

### Impact of electron dose on identification

Imaging a biological sample by an electron beam induces beam damage. The dose used during the collection of a tomography tilt series (typically 1-5 e⁻/Å² for one tilt image and 100-160 e⁻/Å² for an entire tilt series) is thought to break most covalent bonds in the sample multiple times over^69–71^. While this renders it impossible to image a cell by cryoET and subsequently successfully amplify the same cell’s DNA, here we systematically explored lower electron doses regarding their compatibility with subsequent PCR or whole genome amplification. We observed that a dose range of 0.0001 up to 0.01 e⁻/Å² can indeed allow for successful DNA amplification and downstream analysis. Importantly, these permissive electron doses still provide projection images that allow distinguishing different morphotypes of bacteria and archaea. The successful detection of relatively small and thin Asgard archaea demonstrates that electron beam induced damage is not a limitation for our method. Images acquired at electron doses compatible with downstream DNA analysis enables clear visualization of a broad range of target organisms, with the probable exception of ultra-small archaea and bacteria (such as DPANN and CPR) and viruses.

Therefore, our methods can enable species identification by imaging a cell by cryoET, localizing similar cells by low dose imaging and capturing these via LMD, followed by DNA amplification and identification. This approach benefits greatly from a distinct morphology of the target organism that can be recognized in low dose images and subsequently guides LMD of target areas. For samples where target organisms do not differ significantly from the other organisms of the microbial community, even high magnification imaging (e.g. tomography view) by non-permissive electron doses would not enable confident correlation. For such samples it will be important to obtain more replicates of both candidate cells and negative controls for more confident identification. An alternative strategy could be applicable e.g. to filamentous or otherwise large organisms, where one end of a filament can be imaged by cryoET and the another part (end) of the same organism that has not been exposed to high dose can be captured by LMD and identified. Representative examples for such microbial organisms are plentiful and include e.g. *Chloroflexota*, *Streptomycetes*, multicellular cyanobacteria, giant bacteria, Asgard archaea, organisms with branching morphologies, or eukaryotes in general.

### Alternative applications of the combined cryoEM-LMD approach

In our study we analyzed the DNA of captured cells for identification and genome assembly. Classical LMD approaches are however also highly successfully combined with the analyses of other classes of biomolecules including RNA (transcriptomics) and proteins (proteomics). In the future, the combination of our cryoEM-LMD approach with Omics downstream analysis could be a beneficial strategy for the analysis of low numbers of cells of any complex sample (e.g. environmental samples or tissue). Transcriptomics may also be leveraged for cell identification via analyzing e.g. 16S rRNAs. The combination of proteomics of low numbers of captured cells together with cryoET-enabled visual proteomics of similar cells could potentially also enable the identification of cellular proteins seen by cryoET. In a preliminary experiment, we explored the prospective of applying proteomics to captured cells from an EM grid. Excitingly, for 50 and 500 captured *E. coli* cells, we detected 0-112 and 361-404 proteins, respectively, representing 0-4% and 11-15% of the expected hits from an *E. coli* culture (Extended Data Fig. 12). Finally, with advances in lipidomics and metabolomics, also these approaches may offer themselves for integration. In general, the higher copy number of biomolecules that are analyzed in non-DNA-Omics approaches could have an advantage in overcoming electron dose sensitivity in the future.

In our study we focused on bacteria and archaea, however, the abovementioned Omics approaches may be even more amenable to eukaryotic organisms, because of the much higher number of biomolecules per cell and the larger cell size. It therefore may be routinely possible to record cryotomograms from a subvolume of a given cell and utilize the remainder of the cell for capturing and downstream analyses, presenting potential for environmental samples but also for biomedical samples and model systems like heterogeneous cell cultures.

### LMD for bacteria and archaea

Application of LMD to bacteria and archaea is limited by the resolution in LM and the challenge of precise and clean capture of small cells. Despite this limitation LMD was applied to study environmental bacteria^72^. However, in most cases, LMD was combined with FISH or specific staining in order to facilitate single cell detection and even then, often large bacterial colonies or aggregates were collected^73,74^. Therefore, LMD was mainly applied in studies focusing on large targets such as host-microbe assemblies^75,76^, biofilms^77–79^ and microbial mats^80,81^. In contrast, our approach allows for LMD to be more commonly applied to bacteria and archaea, since it overcomes the small microbial cell size and light microscopy resolution limitations by combined EM imaging.

## Conclusion

In conclusion, our study provides the groundwork for combining cryoET imaging with complementary approaches in order to identify cells and/or learn about their biology via Omics methods on the level of a single or a few individual cells. This will impact the field of environmental biology, allowing culture-independent studies on an EM grid, as well as classical cell biological research on microbial and eukaryotic model systems.

## Acknowledgments

We thank Christa Schleper and Thiago Rodrigues-Oliveira for sharing a culture of *Ca.* L. ossiferum. We thank Sibylle Pfammatter for performing mass spectrometry data acquisition and analysis. We thank Shinichi Sunagawa and Roland Hatzenpichler for extensive discussions. We thank the imaging platform ScopeM at ETH Zürich and Functional Genomics Center Zurich. M.P. was supported by the European Research Council (101000232) and the NOMIS Foundation.

## Statement of contribution

N.P. designed and optimized setups for MMI CellCut and Leica LMD7 (with help and input from C.G.). N.P. performed cryoEM sample preparation, data acquisition, processing and analysis. N.P. performed laser microdissection from EM grids and all downstream experiments. C.E. generated all bacterial mutants. U.R-C. assembled genomes and performed back-mapping calculations. N.P. analyzed results of genome assembly and back-mapping.

N.P. performed 16S rRNA amplicon and shotgun sequencing data processing and analysis.

N.P. performed mass spectrometry sample preparation and data analysis. N.P. drafted the manuscript, N.P. and M.P. revised the manuscript. N.P. and M.P. conceived the study.

## Methods

### Bacterial growth conditions and mutant generation

*E. coli* strains were cultured in liquid Luria-Bertani (LB) medium at 37 °C with shaking at 200 rpm, or grown on LB medium solidified with 1.5% (w/v) Difco agar. *E. coli* containing pBAD-mCherry was cultured in LB media supplemented with 100 μg ml^−1^ ampicillin, mCherry gene expression was induced by adding 0.03% arabinose. *C. crescentus* NA1000 was cultured in liquid Peptone Yeast Extract (PYE) medium at 30 °C with shaking at 200 rpm, or grown on PYE medium solidified with 1.5% (w/v) Difco agar. *P. luteoviolacea* HI1 *macB-*mCherry was cultured in liquid Marine Broth (MB) medium at 30 °C with shaking at 200 rpm, or grown on MB medium solidified with 1.5% (w/v) Difco agar. *Anabaena* sp. PCC 7120 was cultivated in liquid Bg11 medium at 28 °C with constant illumination at ∼10 µE m^-2^ s^-1^, shaking at 120 rpm or grown on Bg11 medium solidified with 1.5% (w/v) Difco agar^82^. ‘*Candidatus* Lokiarchaeum ossiferum’ was incubated at 20 °C without shaking.

Chromosomal mutations were created according to previously published protocols^83,84^. Briefly, 1,000 bp overhangs were inserted into the suicide plasmid pCVD443 and confirmed with PCR and sanger sequencing. The plasmid was then transformed into the target strain with electroporation for *E. coli* and conjugation for the *P. luteoviolacea* mutants and plated onto selection media. Colonies that formed on the selection plate were inoculated into liquid media before being counter-selected on agar plates containing 10% sucrose. Resulting colonies on the counter-selection plates were screened via PCR and sequenced for desired mutations.

### Vitrification

*E. coli* cultures at OD_600_ 1-1.4 were diluted to OD_600_ 0.01-0.2 or 0.7-0.9 or kept at the initial OD_600_. *C. crescentus* NA1000 cultures at OD_600_ 0.4-0.7 were diluted to OD_600_ 0.01-0.2. Additionally, *E. coli* TOP10 pBAD-mCherry and *C. crescentus* NA1000 cultures at OD_600_ 0.01-0.2 were mixed at equal volumes right before plunge-freezing. *Pseudoalteromonas luteoviolacea* HI1 macB-mCherry cultures at OD_600_ 4.3 were diluted to OD_600_ 0.1 or kept at the initial OD_600_. *Anabaena* sp. PCC 7120 solid culture from Bg11 plate was resuspended into 100-200 µl of liquid Bg11 medium. The enrichment cultures of ‘*Ca.* L. ossiferum’ were removed from the culture under a nitrogen atmosphere and split into 1.5 ml tubes and kept in a nitrogen atmosphere until plunge-freezing. For each of these samples, 3.5 μl (and 2.2 μl for the *E. coli* and *C. crescentus* NA1000 mix) of the culture were applied to glow-discharged copper EM grids (R2/1, Quantifoil), automatically blotted for 6, 7 or 8 s using Teflon sheet on one side and plunged into liquid ethane-propane using a VitrobotMarkIV (ThermoFisherScientific)^55^or a Leica GP2 (Leica Microsystems). Some plunge-frozen grids were clipped into autogrids and all grids were stored in liquid nitrogen.

### Cryo-electron microscopy

Micrographs were recorded on Titan Krios transmission electron microscopes (cryoTEM) (Thermo Fisher Scientific) operating at 300 kV and equipped with Quantum LS filter and K3 direct electron detectors (Gatan) (Krios2), and BioContinuum imaging filter and K3 direct electron detectors (Gatan) (Krios3). All data were acquired using SerialEM^85^.

Images for the grid atlas were collected at 135x magnification. After that, some grids were imaged with higher magnifications in order to irradiate cells with target electron doses. Imaging parameters/settings used in this work are presented in Extended Data Table 1.

### Preparation of EM grids for laser microdissection

EM grids were stored in liquid nitrogen and were transferred to room temperature by either direct incubation in ice cold 99% ethanol, or by slowly drying in liquid nitrogen atmosphere for 3 min followed by incubation in ice cold 99% ethanol. In both cases, upon ethanol fixation, grids were air dried.

### Laser microdissection from EM grids

Leica LMD7 and MMI CellCut microscopes were used for development of approaches for cell dissection from EM grids. MMI CellCut microscope was used for capturing cells from EM grid followed by different downstream experiments. Both the MMI setup 1 and 2 were used for cell dissection and collection. Target areas from EM grids were dissected using 60x objective, 0.001 mW laser power, 250 μm/sec dissection speed, 0-8 μm focus, 500 Hz laser frequency. Dissected cells or empty areas from EM grid were collected into 0.2 μl tube using the adhesive cap of the tube.

### PCR after LMD

50 µl of prepared PCR master mix (GoTag, including polymerase, nucleotides and primers) were added into each MMI tube immediately after collection of dissected cells into the tubes. The tubes were inverted to expose the dissected cells to the PCR solution. The tubes were kept at 20 °C until the end of sample collection. Inverted tubes were vortexed for 10 s, placed into heating block and incubated at 95 °C for 10 min without shaking. After the incubation, tubes were vortexed for 2 s and spun down for 30 s. Tubes were placed in a thermocycler for PCR. *mCherry* gene specific forward (’5-AGGGCGAGGAGGATAACATG-3’) and reverse (5’-CTTGTACAGCTCGTCCATGC-3’); *sepN* gene specific forward (5’-ATGACTAGGAGTACTGACCAAAATTTACTTGTCT-3’) and reverse (5’-TTATTTCTTTTTATTCCAGGGTAGGGCATAAGTC-3’); universal bacterial 16S rRNA gene V4 (16SV4) region specific forward 515f (5’-GTGCCAGCMGCCGCGGTAA-3’) and reverse 806r (5’-GGACTACHVGGGTWTCTAAT-3’); and Lokiarchaea-specific 16S rRNA (LkF and LkR)^4^ gene forward (5′-ATCGATAGGGGCCGTGAGAG) and reverse (5′-CCCGACCACTTGAAGAGCTG) primers were used. For the amplification of *mCherry*/*sepN*/16SV4/Lk genes, the following PCR programs were applied: initial denaturation of 95 °C for 10 min, followed by 60 cycles of denaturation at 95 °C for 30/10/30/15 s, annealing at 49/60/53/60 °C for 30/30/60/60 s, elongation at 72/72/72/60 °C for 60/30/60/60 sec, the final elongation lasted 5 min. The PCR products were separated by running 1% agarose gel electrophoresis.

### Whole genome amplification after LMD

The Qiagen REPLI-g Single Cell kit was used for whole genome amplification. The protocol was slightly adapted for MMI 0.2 ml tubes (triple volume was used for each step). A mix of PBS and Buffer D2 was prepared (12 μl of PBS + 9 μl of Buffer D2) and 21 μl of the mix were added into each dissectate-containing MMI tube. Tubes were vortexed upside down for 5 s, and incubated on a heating block for 10 min at 65 °C. After incubation, the tubes were spun down using a table centrifuge and 9 μl of stop solution were added into each tube. 120 μl of master mix were prepared according to the kit’s protocol, added into each tube and vortexed. Tubes were inverted and incubated on a heating block for 8 h at 30 °C. The tubes were then incubated for 3 min at 65 °C in order to inactivate the polymerase, vortexed and spun down and stored at -20 °C till further downstream analysis.

### Sanger sequencing

For sequencing of the specific PCR product, mCherry PCR samples were separated by a 2% agarose gel, the band was excised and DNA was extracted using the QIAquick Gel Extraction Kit (Qiagene). The purified DNA was sent to Microsynth for Sanger sequencing.

### Amplicon sequencing and data analysis

The QIAquick PCR Purification Kit (Qiagene) was used to clean amplified DNA after PCR amplification of the 16SV4 gene. The purified DNA was sent to Novogene for amplicon sequencing and downstream analysis. At Novogene, DNA quality control was performed, the 16S rRNA gene of 16SV4 region were amplified again, amplicon libraries were prepared, and sequencing was performed using Illumina NovaSeq 6000 platform with 2x250 bp paired end read chemistry with 30 or 50 K tags of raw data per sample, followed by data analysis.

The obtained 16S rRNA amplicon sequencing data was used as input for the *Decontam*^61^ software. The data were re-analyzed using prevalence and frequency methods of *Decontam*.

### Short read sequencing and data analysis

DNA after whole genome amplification with REPLI-g kit was sent to Novogene for short read sequencing. At Novogene, DNA quality was performed, control metagenomic libraries were prepared, and sequencing was performed using NovaSeq X Plus Series with 2x150 bp paired end read chemistry with 12 G tags of raw data per sample. The raw reads were analyzed with *mOTUs*^63–65^ software to calculate relative abundances. “Unassigned” after initial run of *mOTUs* reads, were reanalyzed by performing BLAST search.

### Genome assembly

#### DNA sequencing quality control

Raw sequencing reads were assessed for quality using FastQC to evaluate base quality scores, GC content, sequence duplication levels, and adapter contamination. Low-quality bases and residual adapter sequences were removed using Trimmomatic^86^, applying default parameters for paired-end read processing. Only high-quality reads were retained for downstream analyses.

#### Sequencing reads assembly

High-quality reads were assembled *de novo* for each sample using SPAdes (metaspades.py)^87^ with default parameters optimized for metagenomic assemblies. Assembly quality was evaluated based on standard metrics including total assembly size, N50, and contig length distribution.

#### Genome binning

The assembled genomes were reconstructed from assembled contigs using three independent binning approaches: MetaBAT2^88^, MaxBin2^89^, and MetaCoAG^90^, all run using default settings. The resulting bin sets were integrated using *Binning_refiner* (R implementation)^91^ to improve bin consistency and reduce redundancy across methods. This approach reconciles overlapping bins generated by different binning algorithms by identifying shared contigs and consolidating them into refined genome bins, thereby increasing robustness and recovery of high-quality assembled genomes.

When multiple bins from the same sample were assigned to the same genus and species based on downstream taxonomic classification, these bins were concatenated to generate a single representative assembled genome per taxon per sample, reducing redundancy and improving genome completeness.

#### Taxonomic assignment and quality assessment of the assembled genomes

The quality of assembled genomes was evaluated using CheckM^92^ under default settings to estimate genome completeness and contamination based on lineage-specific marker genes. Taxonomic classification was performed using GTDB-Tk^93^, assigning assembled genomes to standardized bacterial and archaeal taxonomy according to the Genome Taxonomy Database, also using default parameters.

### Read mapping to assembled and reference genomes

To quantify the abundance and coverage of *E. coli* in each sample, a read mapping (retromapping) approach was performed against concatenated genomes. For each metagenome, MAGs previously classified as *E. coli* were concatenated to generate a single representative assembly per sample.

Raw sequencing reads were quality-filtered and trimmed using Trimmomatic, and the resulting clean reads were used for downstream mapping. Alignment was carried out using Bowtie2 with default parameters, producing SAM files. These files were subsequently converted to BAM format, sorted, and processed using SAMtools.

From the resulting BAM files, coverage metrics were calculated for each concatenated assembly, including: (i) average sequencing depth (depth of coverage), (ii) breadth of coverage, defined as the proportion of genomic positions covered by at least one sequencing read, and (iii) the total number of mapped reads. These metrics were used to estimate the relative abundance and genomic representation of *E. coli* in each sample.

### Mass spectrometry analyses

40 µl of prepared lysis mix (Triethylammonium bicarbonate, 0.05% n-dodecyl-β-D-maltoside (DDM)) were added into each MMI tube immediately after collection of dissected cells into the tubes. The tubes were inverted to expose the dissected cells to the lysis solution. The tubes were kept at 20 °C until the end of sample collection. Inverted tubes were vortexed for 10 s, placed into heating block and incubated at 95 °C for 10 min without shaking. After the incubation, tubes were vortexed for 2 s and spun down for 30 s, and stored at -20 °C. The samples were sent for proteomics analysis in Functional Genomics Centre Zurich (FGCZ). At FGCZ, all samples were proceeded to lysis, in-solution protein digestion, samples clean-up, proteomic data acquisition by LC-MS/MS, and proteomic data analysis.

## References

1. Oikonomou, C. M. & Jensen, G. J. Cellular Electron Cryotomography: Toward Structural Biology In Situ. Annu. Rev. Biochem. 86, 1–24 (2016).

2. Dietrich, H. M. et al. Membrane-anchored HDCR nanowires drive hydrogen-powered CO2 fixation. Nature 607, 823–830 (2022).

3. Lien, Y.-W. et al. Mechanism of bacterial predation via ixotrophy. Science 386, eadp0614 (2024).

4. Rodrigues-Oliveira, T. et al. Actin cytoskeleton and complex cell architecture in an Asgard archaeon. Nature 613, 332–339 (2023).

5. Nobs, S.-J. et al. An Asgard archaeon from a modern analog of ancient microbial mats. Curr. Biol. 36, 2090–2103.e7 (2026).

6. Hu, B., Lara-Tejero, M., Kong, Q., Galán, J. E. & Liu, J. In Situ Molecular Architecture of the Salmonella Type III Secretion Machine. Cell 168, 1065–1074.e10 (2017).

7. Merino-Salomón, A. et al. Crosslinking by ZapD drives the assembly of short FtsZ filaments into toroidal structures in solution. 10.7554/elife.95557.3 (2025) doi:10.7554/elife.95557.3.

8. Wollweber, F. et al. Microtubules in Asgard archaea. Cell 188, 2451–2464.e26 (2025).

9. Drobnič, T. et al. In situ structure of a bacterial flagellar motor at subnanometre resolution reveals adaptations for increased torque. Nat. Microbiol. 10, 1723–1740 (2025).

10. Briegel, A. et al. Bacterial chemoreceptor arrays are hexagonally packed trimers of receptor dimers networked by rings of kinase and coupling proteins. Proc. Natl. Acad. Sci. 109, 3766–3771 (2012).

11. Kügelgen, A. von et al. In Situ Structure of an Intact Lipopolysaccharide-Bound Bacterial Surface Layer. Cell 180, 348–358.e15 (2020).

12. Navarro, P. P. et al. Cell wall synthesis and remodelling dynamics determine division site architecture and cell shape in Escherichia coli. Nat. Microbiol. 7, 1621–1634 (2022).

13. Gaisin, V. A., Wolferen, M. van, Albers, S.-V. & Pilhofer, M. Distinct life cycle stages of an ectosymbiotic DPANN archaeon. ISME J. 18, wrae076 (2024).

14. Weiss, G. L. et al. Architecture and function of human uromodulin filaments in urinary tract infections. Science 369, 1005–1010 (2020).

15. Lloyd, K. G., Steen, A. D., Ladau, J., Yin, J. & Crosby, L. Phylogenetically Novel Uncultured Microbial Cells Dominate Earth Microbiomes. mSystems 3, 10.1128/msystems.00055-18 (2018).

16. Steen, A. D. et al. High proportions of bacteria and archaea across most biomes remain uncultured. ISME J. 13, 3126–3130 (2019).

17. Hatzenpichler, R., Krukenberg, V., Spietz, R. L. & Jay, Z. J. Next-generation physiology approaches to study microbiome function at single cell level. Nat. Rev. Microbiol. 18, 241–256 (2020).

18. DeLong, E. F., Wickham, G. S. & Pace, N. R. Phylogenetic Stains: Ribosomal RNA-Based Probes for the Identification of Single Cells. Science 243, 1360–1363 (1989).

19. Harrison, J. P. & Berry, D. Vibrational Spectroscopy for Imaging Single Microbial Cells in Complex Biological Samples. Front. Microbiol. 8, 675 (2017).

20. Lorenz, B., Wichmann, C., Stöckel, S., Rösch, P. & Popp, J. Cultivation-Free Raman Spectroscopic Investigations of Bacteria. Trends Microbiol. 25, 413–424 (2017).

21. Hungate, B. A. et al. Quantitative Microbial Ecology through Stable Isotope Probing. Appl. Environ. Microbiol. 81, 7570–7581 (2015).

22. Eyice, Ö. et al. SIP metagenomics identifies uncultivated Methylophilaceae as dimethylsulphide degrading bacteria in soil and lake sediment. ISME J. 9, 2336–2348 (2015).

23. Fortunato, C. S. & Huber, J. A. Coupled RNA-SIP and metatranscriptomics of active chemolithoautotrophic communities at a deep-sea hydrothermal vent. ISME J. 10, 1925–1938 (2016).

24. Nielsen, J. L., Christensen, D., Kloppenborg, M. & Nielsen, P. H. Quantification of cell-specific substrate uptake by probe-defined bacteria under in situ conditions by microautoradiography and fluorescence in situ hybridization. Environ. Microbiol. 5, 202–211 (2003).

25. McGlynn, S. E., Chadwick, G. L., Kempes, C. P. & Orphan, V. J. Single cell activity reveals direct electron transfer in methanotrophic consortia. Nature 526, 531–535 (2015).

26. Kopf, S. H. et al. Heavy water and 15N labelling with NanoSIMS analysis reveals growth rate-dependent metabolic heterogeneity in chemostats. Environ. Microbiol. 17, 2542–2556 (2015).

27. Hatzenpichler, R. et al. In situ visualization of newly synthesized proteins in environmental microbes using amino acid tagging and click chemistry. Environ. Microbiol. 16, 2568–2590 (2014).

28. Couradeau, E. et al. Probing the active fraction of soil microbiomes using BONCAT-FACS. Nat. Commun. 10, 2770 (2019).

29. Parks, D. H. et al. A standardized bacterial taxonomy based on genome phylogeny substantially revises the tree of life. Nat. Biotechnol. 36, 996–1004 (2018).

30. Knierim, B. et al. Correlative microscopy for phylogenetic and ultrastructural characterization of microbial communities. Environ. Microbiol. Rep. 4, 36–41 (2012).

31. Ochner, H. et al. Subcellular chemical mapping using correlated cryogenic electron and mass spectrometry imaging. Nat. Methods 23, 1174–1183 (2026).

32. Schwarz, A. et al. Correlative MS Imaging for in situ cryo-ET. bioRxiv 2025.09.16.676641 (2025) doi:10.1101/2025.09.16.676641.

33. Pierson, J. A., Yang, J. E. & Wright, E. R. Recent advances in correlative cryo-light and electron microscopy. Curr. Opin. Struct. Biol. 89, 102934 (2024).

34. Emmert-Buck, M. R. et al. Laser Capture Microdissection. Science 274, 998–1001 (1996).

35. Liotta, L. A., Conrads, T. P., Howard, M. A., Araujo, R. P. & Petricoin, E. F. Laser capture microdissection. Nat. Rev. Methods Prim. 5, 80 (2025).

36. Hunt, A. L. et al. Extensive three-dimensional intratumor proteomic heterogeneity revealed by multiregion sampling in high-grade serous ovarian tumor specimens. iScience 24, 102757 (2021).

37. Strand, S. H. et al. Molecular classification and biomarkers of clinical outcome in breast ductal carcinoma in situ: Analysis of TBCRC 038 and RAHBT cohorts. Cancer Cell 40, 1521–1536.e7 (2022).

38. Casasent, A. K. et al. Multiclonal Invasion in Breast Tumors Identified by Topographic Single Cell Sequencing. Cell 172, 205–217.e12 (2018).

39. Davis, S., Scott, C., Ansorge, O. & Fischer, R. Development of a Sensitive, Scalable Method for Spatial, Cell-Type-Resolved Proteomics of the Human Brain. J. Proteome Res. 18, 1787–1795 (2019).

40. Rumpler, É. et al. Development of a versatile LCM-Seq method for spatial transcriptomics of fluorescently tagged cholinergic neuron populations. J. Biol. Chem. 299, 105121 (2023).

41. Wilkins, J. M. et al. Proteomics analysis of periplaque and chronic inactive multiple sclerosis lesions. Front. Mol. Neurosci. 17, 1448215 (2024).

42. Bari, M. F., Ngo, S., Bastie, C. C., Sheppard, A. M. & Vatish, M. Gestational diabetic transcriptomic profiling of microdissected human trophoblast. J. Endocrinol. 229, 47–59 (2016).

43. Wang, P. et al. The presence of blastocyst within the uteri facilitates lumenal epithelium transformation for implantation via upregulating lysosome proteostasis activity. Autophagy 20, 58–75 (2024).

44. Cao, Y. et al. Tissue-specific chemical expression and quantitative analysis of bioactive components of Moutan Cortex by laser-microdissection combined with UPLC-Q-Orbitrap-MS technique. J. Pharm. Biomed. Anal. 253, 116537 (2025).

45. Hertig, C. W. et al. Genome-wide characterization of two-component system elements in barley enables the identification of grain-specific phosphorelay genes. BMC Plant Biol. 25, 209 (2025).

46. Lu, P. et al. Transcriptome and genome evolution during HER2-amplified breast neoplasia. Breast Cancer Res. 23, 73 (2021).

47. Mund, A. et al. Deep Visual Proteomics defines single-cell identity and heterogeneity. Nat. Biotechnol. 40, 1231–1240 (2022).

48. Weng, L., Zhang, W., Yan, G., Gao, M. & Zhang, X. Fast and sensitive spatial proteomics using laser capture microdissection and a protein immobilization-based capillary microreactor. Anal. Chim. Acta 1401, 345367 (2026).

49. Huang, P., Li, H., Gao, W., Cai, Z. & Tian, R. A Fully Integrated Spintip-Based Approach for Sensitive and Quantitative Profiling of Region-Resolved in Vivo Brain Glycoproteome. Anal. Chem. 91, 9181–9189 (2019).

50. Hunt, A. L. et al. Pan-cancer multi-omic ERBB2-HER2 characterization using next-generation sequencing and quantitative proteomics. *npj Precis*. Oncol. 10, 153 (2026).

51. Truong, J. X. M. et al. Spatial MS multiomics on clinical prostate cancer tissues. Anal. Bioanal. Chem. 416, 1745–1757 (2024).

52. Hebbar, S., Schulz, W. D., Sauer, U. & Schwudke, D. Laser Capture Microdissection Coupled with On-Column Extraction LC-MSn Enables Lipidomics of Fluorescently Labeled Drosophila Neurons. Anal. Chem. 86, 5345–5352 (2014).

53. Senko, D. et al. Spatially Resolved Lipid Composition of the Human Brain Cortical Layers. Neurosci. Bull. 42, 576–588 (2026).

54. Hinneburg, H. et al. Unlocking Cancer Glycomes from Histopathological Formalin-fixed and Paraffin-embedded (FFPE) Tissue Microdissections*. Mol. Cell. Proteom. 16, 524–536 (2017).

55. Iancu, C. V. et al. Electron cryotomography sample preparation using the Vitrobot. Nat. Protoc. 1, 2813–2819 (2006).

56. Kölble, K. The LEICA microdissection system: design and applications. *J. Mol. Med. (Berl.*, Ger.) 78, B24–5 (2000).

57. Buckanovich, R. J. et al. Use of immuno-LCM to identify the in situ expression profile of cellular constituents of the tumor microenvironment. Cancer Biol. Ther. 5, 635–642 (2006).

58. Kieninger, A.-K. et al. SepN is a septal junction component required for gated cell–cell communication in the filamentous cyanobacterium Nostoc. Nat. Commun. 13, 7486 (2022).

59. Walters, W., et al. Improved Bacterial 16S rRNA Gene (V4 and V4-5) and Fungal Internal Transcribed Spacer Marker Gene Primers for Microbial Community Surveys. mSystems 1, 10.1128/msystems.00009-15 (2015).

60. Parada, A. E., Needham, D. M. & Fuhrman, J. A. Every base matters: assessing small subunit rRNA primers for marine microbiomes with mock communities, time series and global field samples. Environ. Microbiol. 18, 1403–1414 (2016).

61. Davis, N. M., Proctor, D. M., Holmes, S. P., Relman, D. A. & Callahan, B. J. Simple statistical identification and removal of contaminant sequences in marker-gene and metagenomics data. Microbiome 6, 226 (2018).

62. Hosokawa, M. & Nishikawa, Y. Tools for microbial single-cell genomics for obtaining uncultured microbial genomes. Biophys. Rev. 16, 69–77 (2024).

63. Sunagawa, S. et al. Metagenomic species profiling using universal phylogenetic marker genes. Nat. Methods 10, 1196–1199 (2013).

64. Ruscheweyh, H. et al. mOTUs: Profiling Taxonomic Composition, Transcriptional Activity and Strain Populations of Microbial Communities. Curr. Protoc. 1, e218 (2021).

65. Ruscheweyh, H.-J. et al. Cultivation-independent genomes greatly expand taxonomic-profiling capabilities of mOTUs across various environments. Microbiome 10, 212 (2022).

66. Imachi, H. et al. Isolation of an archaeon at the prokaryote–eukaryote interface. Nature 577, 519–525 (2020).

67. Imachi, H. et al. Eukaryotes’ closest relatives are internally simple syntrophic archaea. bioRxiv 2025.02.26.640444 (2025) doi:10.1101/2025.02.26.640444.

68. MacLeod, F. I. et al. An Asgard archaeon with internal membrane compartments. bioRxiv 2025.11.06.686947 (2025) doi:10.1101/2025.11.06.686947.

69. Henderson, R. The potential and limitations of neutrons, electrons and X-rays for atomic resolution microscopy of unstained biological molecules. Q. Rev. Biophys. 28, 171–193 (1995).

70. Glaeser, R. M. Retrospective: Radiation damage and its associated “Information Limitations.” J. Struct. Biol. 163, 271–276 (2008).

71. Xue, H., Zhang, M., Liu, J., Wang, J. & Ren, G. Cryo-electron tomography related radiation-damage parameters for individual-molecule 3D structure determination. Front. Chem. 10, 889203 (2022).

72. Yanagihara, K., Niki, H. & Baba, T. Direct PCR amplification of the 16S rRNA gene from single microbial cells isolated from an Antarctic iceberg using laser microdissection microscopy. Polar Sci. 5, 375–382 (2011).

73. Gloess, S., Grossart, H.-P., Allgaier, M., Ratering, S. & Hupfer, M. Use of Laser Microdissection for Phylogenetic Characterization of Polyphosphate-Accumulating Bacteria. Appl. Environ. Microbiol. 74, 4231–4235 (2008).

74. Klitgaard, K., Mlbak, L., Jensen, T. K., Lindboe, C. F. & Boye, M. Laser capture microdissection of bacterial cells targeted by fluorescence in situ hybridization. BioTechniques 39, 864–868 (2005).

75. Roux, B. et al. An integrated analysis of plant and bacterial gene expression in symbiotic root nodules using laser-capture microdissection coupled to RNA sequencing. Plant J. 77, 817–837 (2014).

76. Lavelle, A. et al. Spatial variation of the colonic microbiota in patients with ulcerative colitis and control volunteers. Gut 64, 1553 (2015).

77. Lenz, A. P., Williamson, K. S., Pitts, B., Stewart, P. S. & Franklin, M. J. Localized Gene Expression in Pseudomonas aeruginosa Biofilms. Appl. Environ. Microbiol. 74, 4463–4471 (2008).

78. Pérez-Osorio, A. C., Williamson, K. S. & Franklin, M. J. Heterogeneous rpoS and rhlR mRNA Levels and 16S rRNA/rDNA (rRNA Gene) Ratios within Pseudomonas aeruginosa Biofilms, Sampled by Laser Capture Microdissection. J. Bacteriol. 192, 2991–3000 (2010).

79. Williamson, K. S. et al. Heterogeneity in Pseudomonas aeruginosa Biofilms Includes Expression of Ribosome Hibernation Factors in the Antibiotic-Tolerant Subpopulation and Hypoxia-Induced Stress Response in the Metabolically Active Population. J. Bacteriol. 194, 2062–2073 (2012).

80. Mlewski, E. C. et al. Characterization of Pustular Mats and Related Rivularia-Rich Laminations in Oncoids From the Laguna Negra Lake (Argentina). Front. Microbiol. 9, 996 (2018).

81. Gérard, E. et al. Key Role of Alphaproteobacteria and Cyanobacteria in the Formation of Stromatolites of Lake Dziani Dzaha (Mayotte, Western Indian Ocean). Front. Microbiol. 9, 796 (2018).

82. Rippka, R., Deruelles, J., Waterbury, J. B., Herdman, M. & Stanier, R. Y. Generic Assignments, Strain Histories and Properties of Pure Cultures of Cyanobacteria. Microbiology 111, 1–61 (1979).

83. Shikuma, N. J. et al. Marine Tubeworm Metamorphosis Induced by Arrays of Bacterial Phage Tail–Like Structures. Science 343, 529–533 (2014).

84. Rocchi, I. et al. A Bacterial Phage Tail-like Structure Kills Eukaryotic Cells by Injecting a Nuclease Effector. Cell Rep. 28, 295–301.e4 (2019).

85. Mastronarde, D. N. Automated electron microscope tomography using robust prediction of specimen movements. J. Struct. Biol. 152, 36–51 (2005).

86. Bolger, A. M., Lohse, M. & Usadel, B. Trimmomatic: a flexible trimmer for Illumina sequence data. Bioinformatics 30, 2114–2120 (2014).

87. Nurk, S., Meleshko, D., Korobeynikov, A. & Pevzner, P. A. metaSPAdes: a new versatile metagenomic assembler. Genome Res. 27, 824–834 (2017).

88. Kang, D. D. et al. MetaBAT 2: an adaptive binning algorithm for robust and efficient genome reconstruction from metagenome assemblies. PeerJ 7, e7359 (2019).

89. Wu, Y.-W., Simmons, B. A. & Singer, S. W. MaxBin 2.0: an automated binning algorithm to recover genomes from multiple metagenomic datasets. Bioinformatics 32, 605–607 (2016).

90. Mallawaarachchi, V. & Lin, Y. Research in Computational Molecular Biology, 26th Annual International Conference, RECOMB 2022, San Diego, CA, USA, May 22–25, 2022, Proceedings. Lect. Notes Comput. Sci. 70–85 (2022) doi:10.1007/978-3-031-04749-7_5.

91. Song, W.-Z. & Thomas, T. Binning_refiner: improving genome bins through the combination of different binning programs. Bioinformatics 33, 1873–1875 (2017).

92. Parks, D. H., Imelfort, M., Skennerton, C. T., Hugenholtz, P. & Tyson, G. W. CheckM: assessing the quality of microbial genomes recovered from isolates, single cells, and metagenomes. Genome Res. 25, 1043–1055 (2015).

93. Chaumeil, P.-A., Mussig, A. J., Hugenholtz, P. & Parks, D. H. GTDB-Tk: a toolkit to classify genomes with the Genome Taxonomy Database. Bioinformatics 36, 1925–1927 (2019).

