## supplemental figures 1-12 for "Linking cryoEM imaging to cellular identity by laser microdissection"

### Extended data

#### Extended Data Table1. EM imaging settings utilized for data acquisition in this work

| Dose, $e^-/A^2$ | Magnification | Spot size | Illumination area, μm | Defocus, μm | C2 aperture | Exposure time, s | cryoTEM |
|---|---|---|---|---|---|---|---|
| 0.0001 | 135x LM | 7 | 992 | -450; -200; 0 | 100 | 1 | Krios2 |
| 0.001 | 2250x SA | 11 | 58.2 | -200 | 100 | 0.3 | Krios2 |
| 0.01 | 2250x SA | 9 | 42 | -200 | 100 | 0.3 | Krios2 |
| 0.1 | 2250x SA | 5 | 53 | -200 | 100 | 0.5 | Krios2 |
| 1 | 4800x SA | 4 | 18.5 | -200 | 100 | 1 | Krios2 |
| 6.9 | 19500x SA | 4 | 4.75 | -4.8 | 100 | 1 | Krios2 |
| 0.0015 | 1550x LM | 7 | 95 | -200 | 100 | 0.4 | Krios2 |
| 0.00004 | 135x LM | 7 | 1100 | -520 | 70 | 0.5 | Krios3 |
| 0.0006 | 1200x LM | 7 | 140 | -520 | 70 | 0.5 | Krios3 |

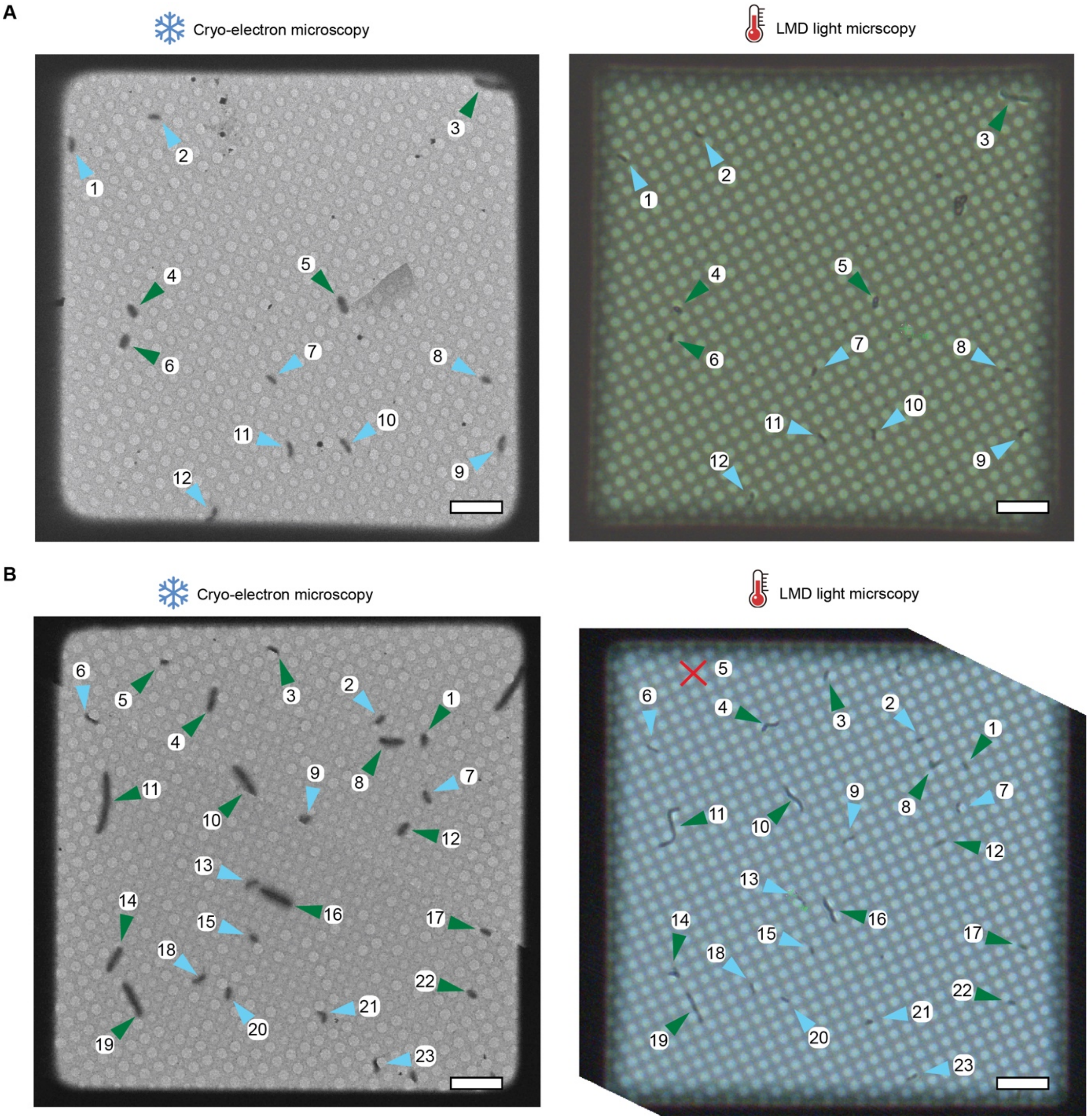


**Extended Data Figure 1. Cells on the grid are preserved after thawing and fixation**

**a, b.** CryoEM and room temperature LM (recorded on MMI CellCut microscope) images of the same areas of an EM grid with *E. coli* and *C. crescentus* cells. Arrowheads/numbers were added to number the corresponding *E. coli* (green arrowheads) and *C. crescentus* (cyan arrowheads) cells in both images, showing that positions of cells are well preserved. In panel **b**, cell number ‘5’ was lost after thawing and fixing the grid. Scale bars, 10 μm.

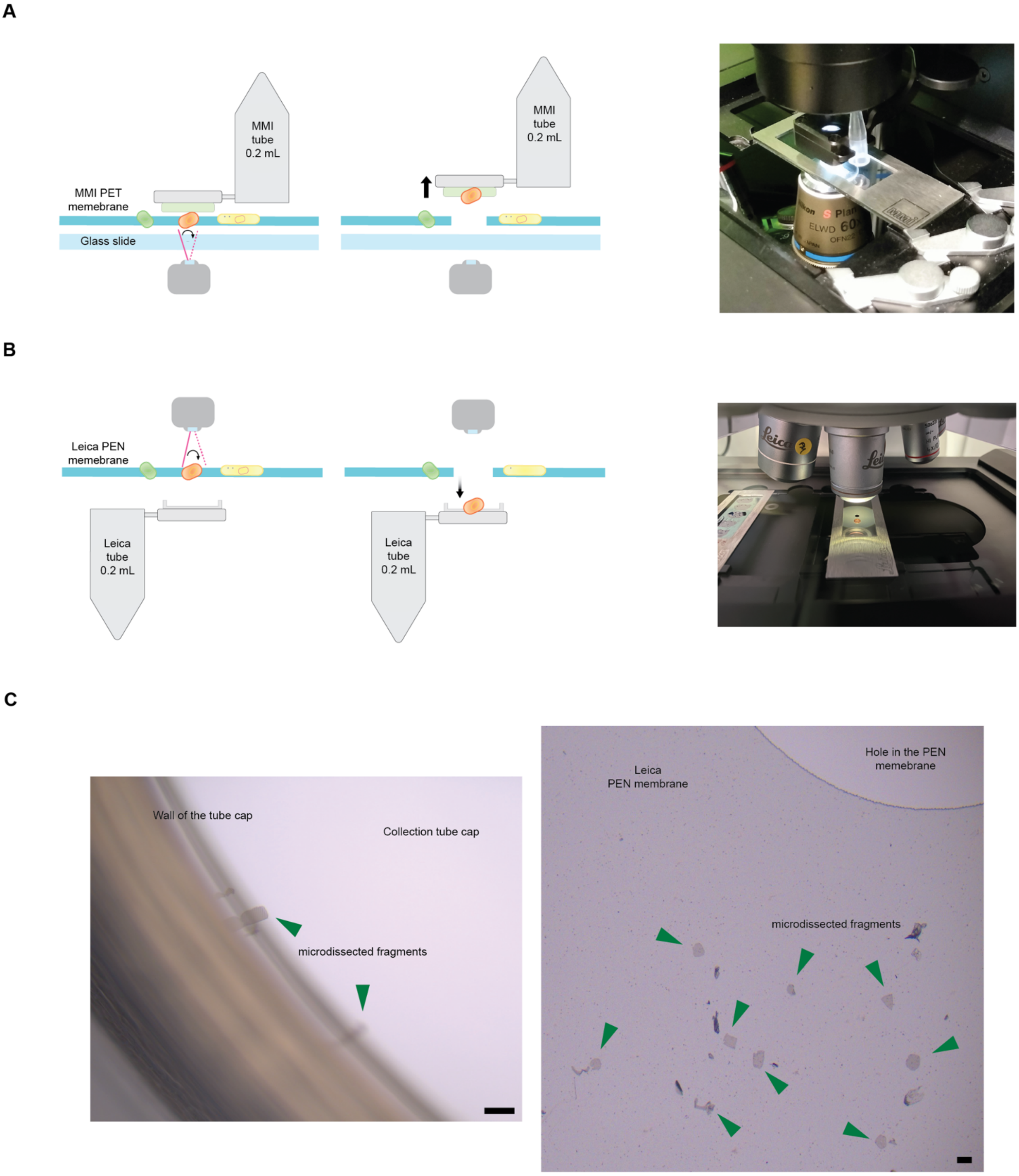


**Extended Data Figure 2. Conventional LMD setups**

**a.** MMI CellCut classical setup: dissection of cells or tissues directly from the PET membrane and collection with adhesive cap (left panel). Image of MMI CellCut microscope (right panel).

**b.** Leica classical setup: dissection of cells or tissues directly from the PET membrane and collection by gravity (left panel). Image of Leica LMD7 microscope (right panel).

**c.** Images of microdissected fragments from the EM grid carbon support collected by gravity into Leica tube (left panel) and attracted to PEN membrane (right panel). Scale bars, 100 μm.

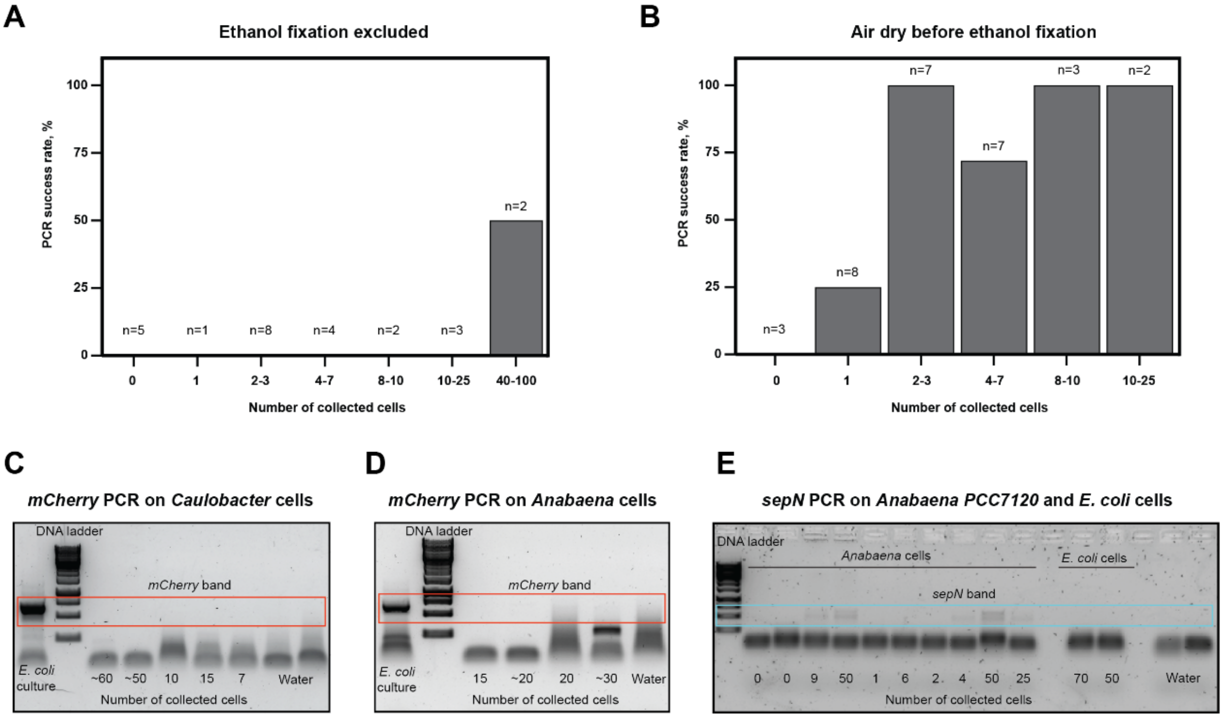


**Extended Data Figure 3. PCR after different procedures and negative controls for targeted PCR.**

**a.** Chart showing *mCherry*-PCR success rate for the *E. coli* strain with *mCherry* encoded on the chromosome when ethanol fixation step was skipped. Amplification was detected only one time for >40 cells.

**b.** Chart showing *mCherry*-PCR success rate for the *E. coli* strain with *mCherry* encoded on the chromosome for grids which were air dried for 3 min before ethanol fixation step. Showing efficient amplification for more than 2 captured cells.

**c.** The agarose gel shows the absence of *mCherry*-PCR amplification for different numbers of captured *C. crescentus* cells. *E. coli* was used as positive control.

**d.** The agarose gel shows *mCherry*-PCR amplification results for different numbers of captured *Anabaena* PCC7120 cells. No specific *mCherry* amplification was detected.

**e.** The agarose gel shows *sepN*-PCR amplification results for different numbers of captured *Anabaena* PCC7120 (encodes s*epN*) and *E. coli* (does not encode s*epN*) cells.

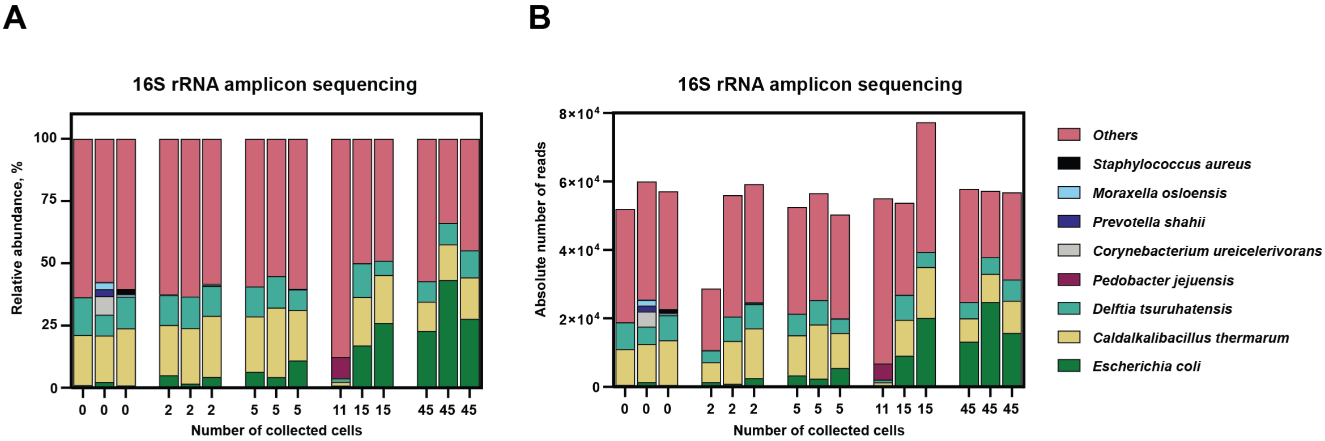


**Extended Data Figure 4. *De novo* identification by 16S rRNA profiling.**

**a.** Chart showing the identification by 16S rRNA amplicon sequencing after LMD and capturing different numbers of *E. coli* cells. Shown are initial relative abundances (before analysis with *Decontam*). *E. coli* was not the prevalent organism in any sample; however, an increasing number of captured cells results in higher *E. coli* relative abundances.

**b.** Chart shows absolute read numbers for the dataset shown in panel **(a)**. An increasing number of captured cells resulted in a higher number of absolute reads of *E. coli*.

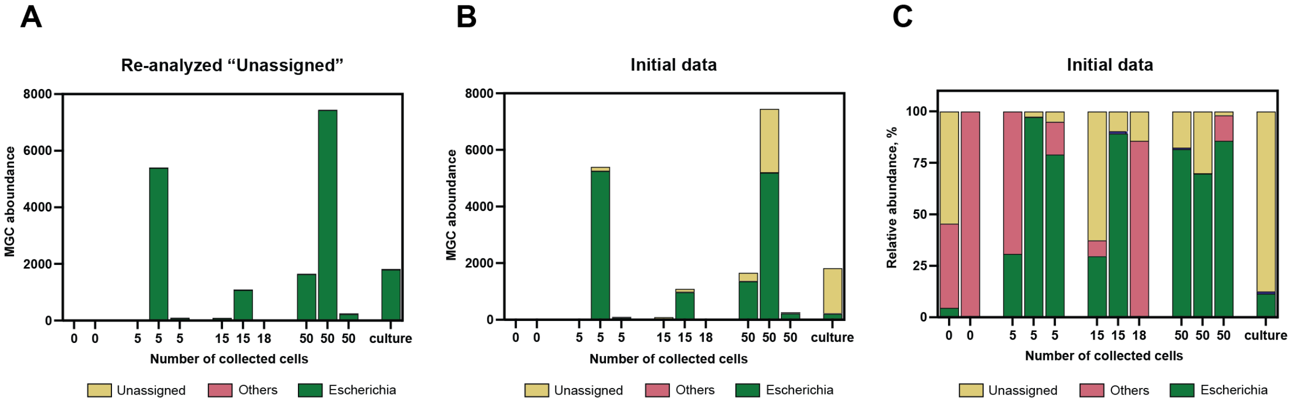


**Extended Data Figure 5. *De novo* identification by marker genes analysis.**

**a.** Chart showing the identification by WGA and shotgun sequencing after LMD and capturing different numbers of *E. coli* cells. Shown are normalized marker gene cluster (MGC) abundance estimates that were calculated using *mOTUs*, for the same dataset shown as in Fig. 5c. For the majority samples, *E. coli* was the prevalent organism.

**b.** Chart showing the initial MGC abundances for the same dataset as shown in panel **(a)**, where “unassigned” were not re-analyzed.

**c.** Chart showing the relative abundances for the same dataset as shown in panel **(b)**.

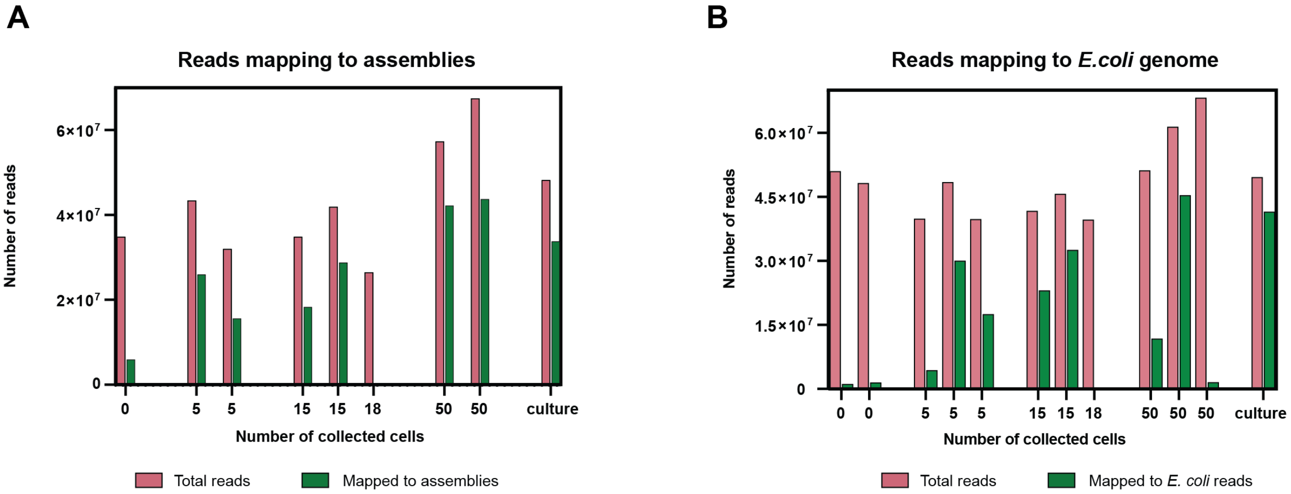



**Extended Data Figure 6. Back mapping of raw reads against different references.**

**a.** Chart showing the total number of raw reads (red) and number of raw reads mapped back to assembled genomes (green) for each sample. The analysis was performed for the same samples shown in Fig. 5c,d. For the most of the samples, the majority of raw reads were mapped back to the obtained genome.

**b.** Chart showing the total number of raw reads (red) and number of raw reads mapped back to the reference *E. coli* genome (green) for each sample. The analysis was performed for the same samples as shown in Fig. 5c,d. For 5 out of 9 samples, the majority of raw reads were mapped back the reference genome. For the 0 cell samples only minor number of reads were mapped back to the reference genome.

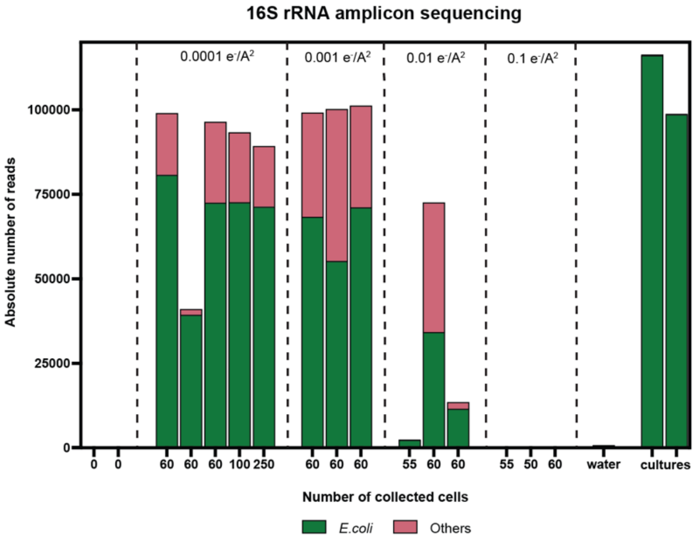


**Extended Data Figure 7**. ***De novo* identification by 16S rRNA profiling approach upon cryoEM imaging**

Chart showing the identification by 16S rRNA amplicon sequencing after LMD and capturing different numbers of *E. coli* cells exposed to different electron doses during cryoEM imaging. *E. coli* was the prevalent organism for all samples, except for samples imaged at 0.1 $e^-/A^2$. Chart shows absolute read numbers for the dataset shown in Fig. 6c.

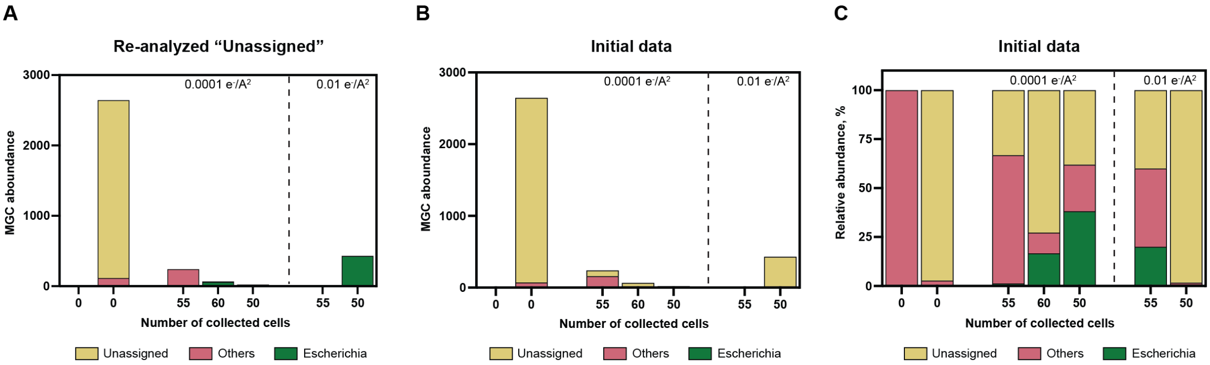


**Extended Data Figure 8. *De novo* identification by marker genes analysis upon cryoEM imaging.**

**a.** Bar chart showing MGC abundance for captured *E. coli* cells imaged at 0.0001 and 0.01 $e^-/A^2$, for the same dataset shown in Fig. 6c. MGC abundance calculated by *mOTUs* software with manually re-analysis of the unassigned gene clusters.

**b.** Chart showing the initial MGC abundances for the same dataset shown in panel **a**, where “unassigned” were not re-analyzed.

**c.** Chart showing the relative abundances for the same dataset shown in panel **b**.

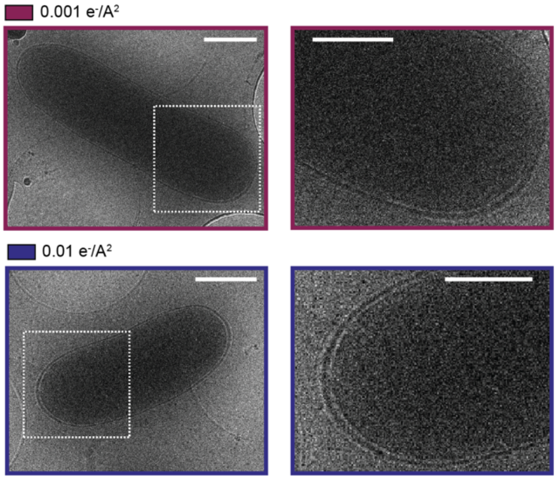


**Extended Data Figure 9**. **Examples of cryoEM images compatible with downstream DNA analysis**

Examples of electron micrographs of *E. coli* cell imaged with 0.001 and 0.01 $e^-/A^2$ at different imaging settings. Scale bars, 1 µm (left panels) and 500 nm (right panels).

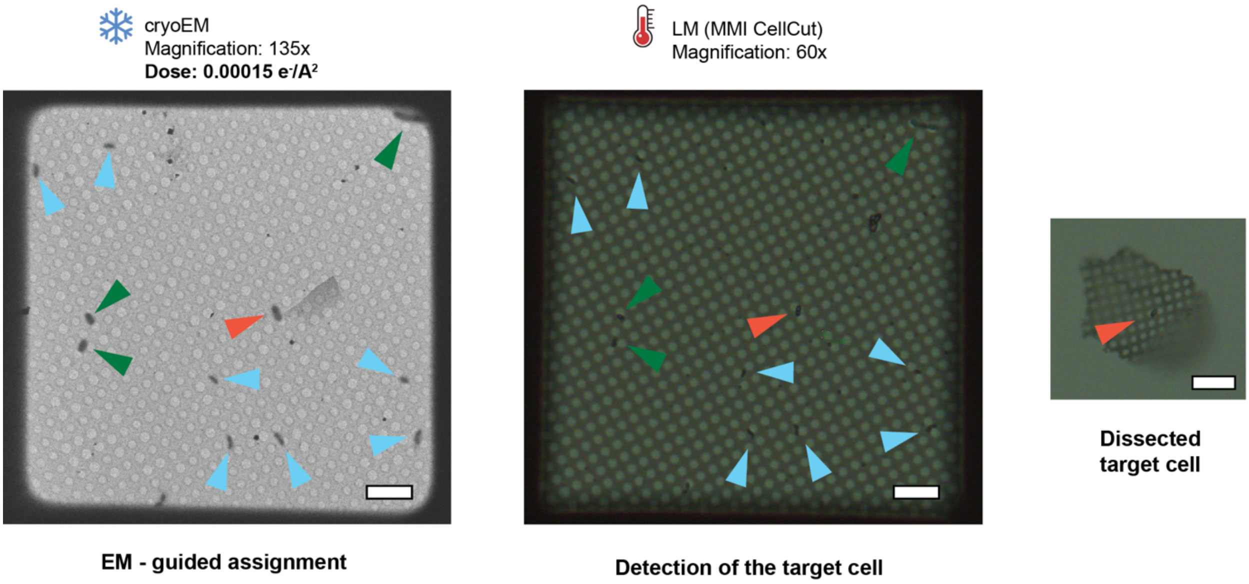


**Extended Data Figure 10. EM-guided dissection from a mixed population.**

Shown is another example of EM-guided dissection of an *E. coli* cell from a mixed population of cells (related to Figure 7). First, the morphotype of a target cell is assigned by imaging with compatible electron doses in cryoTEM (left panel). Next, the grid is transferred to an LMD instrument and EM-guided detection of the target cell is accomplished (middle panel). Upon successful detection, the target cell is dissected by the laser (right panel). Arrowheads indicate examples of *E. coli* cells (green), *C. cresentus* cells (cyan) and the target *E. coli* cell (red). Scale bars, 10 µm.

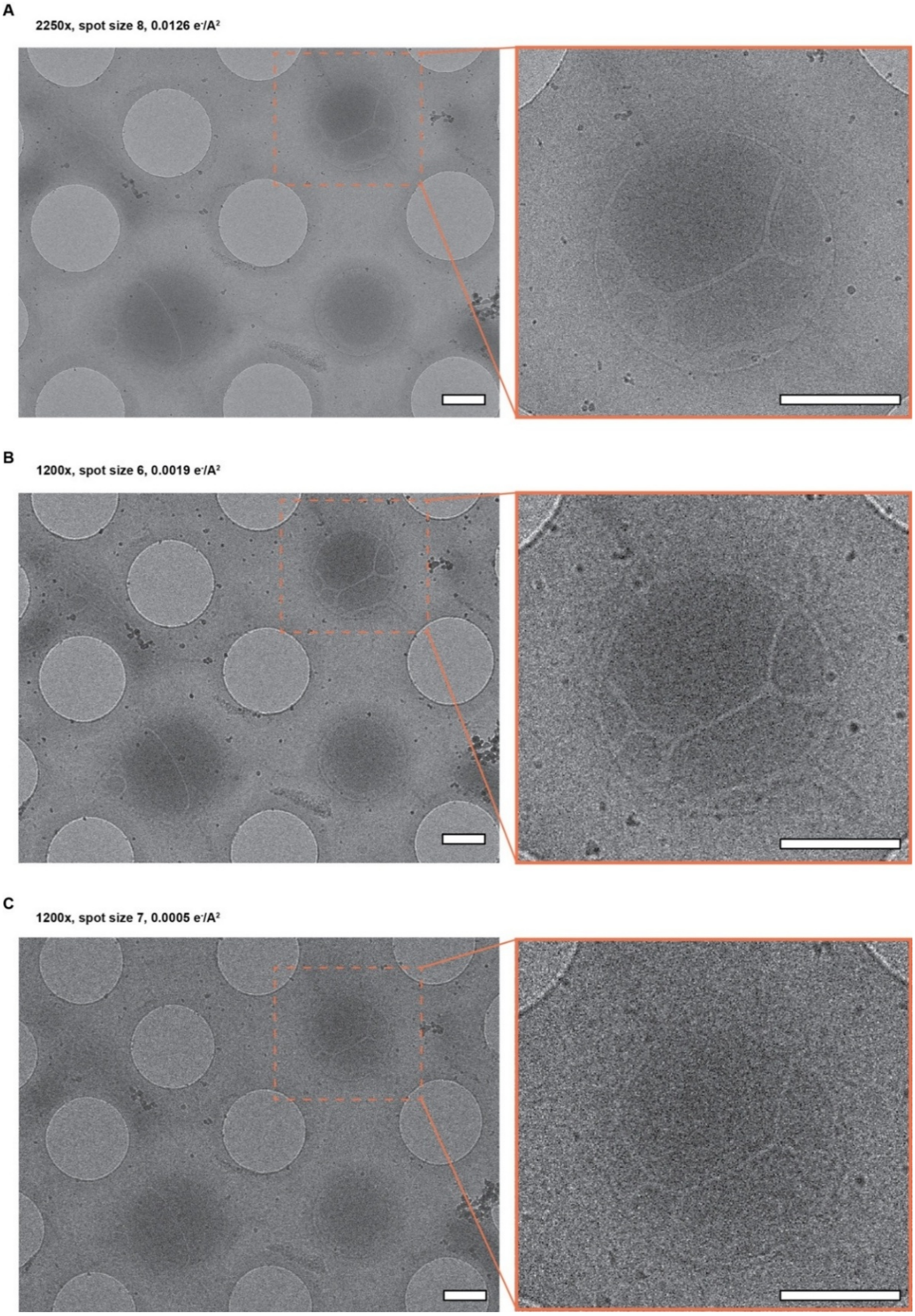


**Extended Data Figure 11. Visualization of Asgard archaeal cells using different electron doses.**

2D projection images of the same ‘*Ca.* L. ossiferum’ cells recorded at different electron doses. Note that the electron doses used for panels b/c are compatible with downstream DNA analysis. No filters were applied. Scale bars, 1 µm.

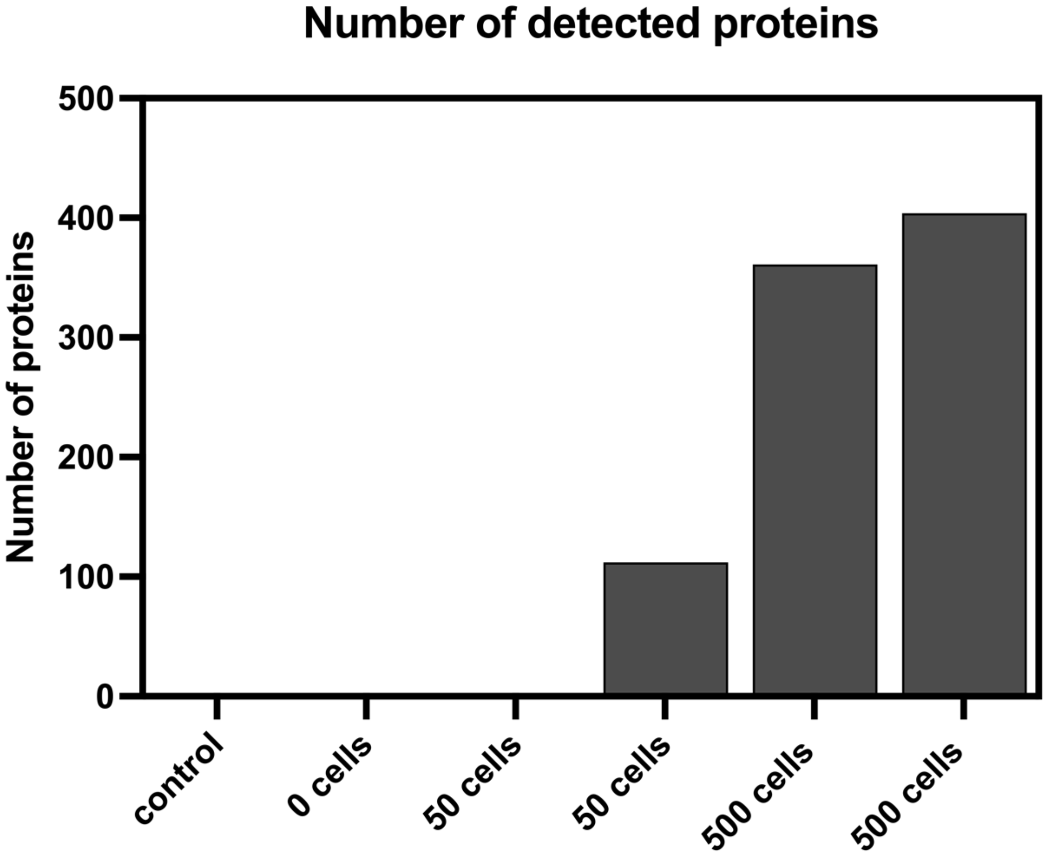


**Extended Data Figure 12. Mass spectrometry analysis of captured *E. coli* cells.**
Chart showing the number of unique *E. coli* proteins detected by mass spectrometry (LC-MS/MS), for different numbers of captured *E. coli* cells.
